# Temporal phenotyping reveals root and shoot growth dynamics QTLs in a barley recombinant population

**DOI:** 10.64898/2026.12.09.772574

**Authors:** Shiyan Jia, Kerstin A. Nagel, Laura Verena Junker-Frohn, Henning Lenz, Asis Shrestha, Benjamin Stich, Fabio Fiorani

**Affiliations:** Institute of Bio and Geosciences, IBG-2: Plant Sciences, Forschungszentrum Jülich GmbH, 52425 Jülich, Germany; Julius Kühn Institute (JKI) - Federal Research Centre for Cultivated Plants, Institute for Breeding Research on Agricultural Crops, 18190 Sanitz OT Groß Lüsewitz, Germany; Utilization of Plant Genetic Resources for Breeding Purposes, University of Rostock, D-18051 Rostock, Germany

**Author notes:** Corresponding author: Fabio Fiorani.

**Keywords:** Barley, High-throughput phenotyping, Temporal phenotyping, Root system architecture, Relative growth rate, Quantitative trait loci, Double round-robin population, Seedling growth

## Abstract

In temperate cereals, leaf area and tiller development are linked to pre-flowering biomass accumulation. However, aboveground phenotyping is rarely coupled to analyses of root system morphology in the same study. Moreover, organ growth trajectories and growth rates are seldom measured. Using the phenotyping imaging platform GrowScreen-Rhizo 3, we phenotyped root and shoot development until 21 days after transplanting of 229 barley recombinant inbred lines (RILs) from three barley double round-robin (HvDRR) subpopulations. Our data show distinct growth trajectories among RILs and reveal additional phenotypic variation compared to endpoint measurements. Quantitative trait locus (QTL) analyses detected 15 QTLs for morphological and biomass accumulation traits, comprising 9 QTLs for root and 6 for shoot traits. 10 of the 15 QTLs were associated with relative growth rates. Individual QTLs explained 10.1–48.7% of the phenotypic variance within the respective subpopulations. While 14 of the 15 QTLs colocalized with known QTLs, we detected a novel QTL named Hv-RGR_PLA_-Q2. We identified positional candidate genes within these intervals, with support from parental genic structural variant contrasts and functional annotations. Our study highlights that temporal non-invasive phenotyping can reveal uncharacterized variation and novel candidate genomic regions underlying root and shoot development in barley.

## Introduction

Barley (*Hordeum vulgare* L.) is a major cereal crop used for animal feed, malting and food production (Baik and Ullrich, 2008; Dawson *et al*., 2015; FAO, 2017). Because of its economic importance, barley has been widely studied to identify genetic variation underlying grain yield and yield components. For example, association mapping studies based on field experiments in multiple environments have identified loci associated with grain yield, grain number per spike, spike number per unit area and thousand-grain weight (Comadran *et al*., 2011; Pasam *et al*., 2012; Saade *et al*., 2016; Ogrodowicz *et al*., 2023; Genievskaya *et al*., 2025).

A more limited number of studies have found substantial variation in barley root system architecture traits and identified quantitative trait loci (QTLs) associated with root length, depth, angle and branching. A subset of these studies characterized root system architecture at seedling stages in controlled environment experiments (Robinson *et al*., 2016; Jia *et al*., 2019; Sangiorgi *et al*., 2026). Seven QTLs and associated candidate genes were identified for seminal root angles and numbers using 330 doubled haploid barley genotypes grown for six days in clear pots filled with a pine bark substrate (Robinson *et al*., 2016). Using a spring barley diversity panel of 221 accessions grown in rhizoboxes filled with a peat-based substrate until 12 days after sowing a 1.9- to 4.2-fold variation was found for 6 root system architecture traits (Jia *et al*., 2019). In the same study 55 QTLs were described explaining 12 % of the phenotypic variance for seminal root numbers and 48% for root system depth. Genome wide association mapping of a collection of 400 genotypes grown on blotting paper until 14 days after germination identified 106 QTLs accounting for 25 to 61% variation in seven root system architectural traits (Sangiorgi *et al*., 2026). However, quantitative aspects of biomass partitioning and growth coordination can only be addressed considering above- and below-ground traits simultaneously. Field experiments conducted in a barley diversity panel of 192 genotypes addressed the relationship between main stem and tiller nodal roots and identified 11 QTL intervals in root architectural and anatomical traits (Oyiga *et al*., 2020). Along these lines, a few studies focused on the relationship between root phenotypes and agronomic performance including assessment in multi-environment field trials (Cabeza *et al*., 2025; Alahmad *et al*., 2025). Moderate associations were found for seedlings root traits such as relatively steeper root angles and thousands kernel weight of a population of 113 barley RILs. Along similar lines measurements of root numbers estimated after excavation of soil-cores were combined with aerial phenotyping to predict variation in root and shoot traits (Alahmad *et al*., 2025). These approaches provide valuable information about trait relationships across organs and developmental stages.

In addition to considering together root and shoot development, repeated observations of individual plants offer an important opportunity to determine how those relationships develop over time because a certain size attained at an experimentally selected time point may be accounted for by different growth rates and duration. Therefore, knowledge of growth trajectories provides phenotypic parameters for comparing genotypic biomass accumulation dynamics. The value of time-course phenotyping experiments was demonstrated by detection of QTLs related to shoot growth dynamics (Neumann *et al*., 2017; Mikołajczak *et al*., 2020). Image-based analysis of biomass accumulation identified QTLs within different developmental time intervals, including transient associations during early growth stages and more persistent associations during later ones (Neumann *et al*., 2017). Repeated imaging of a barley RIL population also revealed changing phenotypic responses during drought and recovery, with relative drought effects on image-derived traits showing both positive and negative correlations with those on spike traits and thousand-grain weight at maturity (Mikołajczak *et al*., 2020). Extending this temporal perspective to root systems and to individual root classes enables addressing more detailed aspects such as the contributions of seminal and lateral roots to whole root system development. Observing these components alongside shoot expansion can reveal developmental differences that are obscured when each plant is represented only by its phenotype determined at harvest.

Time-course phenotyping can reveal which components of growth contribute to genotypic differences in plant traits. In barley, repeated imaging has distinguished trajectories of biomass accumulation, growth suppression and recovery under contrasting water availability (Chen *et al*., 2014). At the organ level, variation at *Ppd-H1* affected final leaf size through changes in growth duration, without significantly altering leaf elongation rate under the tested conditions (Digel *et al*., 2016). Daily imaging of a barley recombinant inbred population further identified additional QTLs for leaf elongation under control and saline conditions, with some associations restricted to individual measurement dates (Ward *et al*., 2019). Together, these studies indicate that endpoint traits and growth dynamics capture different but related aspects of phenotypic variation in barley.

Automated imaging of plants grown in soil-filled rhizotrons allows simultaneous measurements of root and shoot traits of the same plants. GrowScreen-Rhizo 3 was developed to repeatedly image shoots and roots visible at the transparent rhizotron surface and demonstrated substantial root and shoot variation among barley genotypes, including the parents of the barley double round-robin population which we used in our study (Junker-Frohn *et al*., 2026). Applying this capability to segregating populations allows us to relate variation in root-class growth, root-system expansion and shoot development to genetic maps.

The central question remains how much additional phenotypic and mapping information these temporal observations provide beyond measurements made at harvest. The barley double round-robin population, HvDRR, provides a genetic framework for addressing this question. It comprises 45 recombinant inbred line subpopulations derived from crosses among 23 diverse parental inbreds, with genetic maps available for the individual subpopulations (Casale *et al*., 2022). Previous analyses have identified loci for grain size, flowering time, plant height, and flag-leaf dimensions, enabling comparisons between seedling growth loci and previously mapped traits within matching HvDRR subpopulations (Shrestha *et al*., 2022; Cosenza *et al*., 2024; Lapasiya *et al*., 2026). Structural variant (SV) information for the parental inbreds supplies a further source of evidence for selecting positional candidate genes within QTL intervals (Weisweiler *et al*., 2022). Together, these resources support the development of testable hypotheses about relationships among early growth traits and their possible connections to later development.

In this study, we used three HvDRR subpopulations to investigate vegetative root and shoot development in barley grown in rhizotrons for 21 days after transplanting. The three HvDRR subpopulations, HvDRR31 (IG128216 × Lakhan), HvDRR38 (HOR12830 × CM67) and HvDRR46 (Kharsila × Kombyne), were selected because their respective parents displayed considerable variation for several traits resulting in contrasting phenotypes for leaf area, shoot biomass, visible root length, root-system expansion, and root-to-shoot allocation (Junker-Frohn *et al*., 2026). We asked: (i) how much phenotypic variation is present among HvDRR RILs for root and shoot traits measured destructively at the end of the experiment as well as for temporally resolved growth rates obtained based on daily imaging; (ii) which QTLs and candidate genes could be identified based on phenotypes collected only at the experiment endpoint; (iii) which QTLs and candidate genes could be identified using growth rates computed from shoot and root growth trajectories.

## Results

### Phenotypic variation in shoot and root traits at harvest

The phenotyping experiment was performed with three subsequent screening runs using reference lines to account for within-run positional effects and for between-run data normalization, as described in Material and Methods. During these three sequential experimental runs, we recorded environmental conditions for the phenotyping platform in the greenhouse (Table S1 and Figure S1). Overall average day and night temperature and relative humidity values were similar between the three runs. Mean daily light integral (DLI) was 15.85 mol m^−2^ d^−1^ in run 3, approximately 29% higher than in runs 1 and 2 (12.28 and 12.33 mol m^−2^ d^−1^, respectively). Under these conditions, at 21 days after transplanting (DAT), shoot dry weight of the reference plants (mean ± SD) was 0.54 ± 0.24 g in run 1, 0.45 ± 0.23 g in run 2, and 0.67 ± 0.21 g in run 3.

At 21 DAT, based on imaging data and destructive measurements we quantified variation in 17 traits from 427 plants representing 229 recombinant inbred lines (RILs). The three subpopulations comprised 130 HvDRR31 RILs, 69 HvDRR38 RILs and 30 HvDRR46 RILs. The overall comparison among the 229 RILs detected significant differences for 15 of the 17 traits (q < 0.05). The two exceptions were shoot length (SL, q = 0.0596) and root system depth (RSD, q = 0.6004). In a separate comparison of the three subpopulation means, nine traits differed significantly (q < 0.05). These were SL, seminal root length (SRL), lateral root length (LRL), planar root length (PRL), root system width (RSW), convex hull area (CHA), tiller number (TN), scanned leaf area (ScLA) and predicted leaf area (PLA) (Supplementary Table S2a).

Across the three subpopulations, average shoot fresh weight (SFW), PLA and ScLA of all RILs were 7.72 g, 188.63 cm^2^, and 189.69 cm^2^, respectively. Furthermore, these traits showed similar coefficients of variation (CVs = 31.8–36.4%). The closely matching means and similar CVs of PLA and ScLA indicated that image-based prediction and destructive scanning captured comparable variation in leaf area. SFW and ScLA had similar, moderate broad-sense heritability (H^2^) estimates of 0.38 and 0.37, respectively, whereas PLA had a lower H^2^ estimate of 0.24. TN showed greater variation (CV = 39.5%) and relatively low heritability (H^2^ = 0.21). SL averaged 45.69 cm and showed less variation (CV = 12.2%), with an H^2^ estimate near zero. Plant height (PH) averaged 26.36 cm (CV = 25.8%) and had a relatively low heritability (H^2^ = 0.20). Thus, the extent of variation of shoot traits was not consistently mirrored by a similar relative magnitude of heritability values (Figure 1A–D; Figure S2; Table 1).

**Table 1.** Phenotypic variation within 229 recombinant inbred lines.

| **Trait** | **Unit** | **Mean** | **SD** | **Min** | **Max** | **CV (%)** | **H<sup>2</sup>** |
|---|---|---|---|---|---|---|---|
| SRL | cm | 484.43 | 141.48 | 124.16 | 1075.56 | 29.2 | 0.53 |
| LRL | cm | 122.36 | 123.98 | 2.22 | 855.96 | 101.3 | 0.05 |
| PRL | cm | 606.79 | 218.29 | 153.11 | 1524.90 | 36.0 | 0.26 |
| RSD | cm | 72.99 | 3.50 | 33.88 | 74.76 | 4.8 | 0.00 |
| RSW | cm | 27.61 | 6.51 | 3.37 | 37.15 | 23.6 | 0.14 |
| CHA | cm<sup>2</sup> | 1548.56 | 442.73 | 102.70 | 2456.49 | 28.6 | 0.00 |
| SFW | g | 7.72 | 2.81 | 0.46 | 15.53 | 36.4 | 0.38 |
| SL | cm | 45.69 | 5.58 | 19.60 | 62.20 | 12.2 | 0.00 |
| TN | count | 3.60 | 1.42 | 0 | 9.00 | 39.5 | 0.21 |
| ScLA | cm<sup>2</sup> | 189.69 | 64.48 | 10.88 | 363.34 | 34.0 | 0.37 |
| PLA | cm<sup>2</sup> | 188.63 | 60.07 | 13.70 | 343.64 | 31.8 | 0.24 |
| PH | cm | 26.36 | 6.81 | 9.80 | 53.16 | 25.8 | 0.20 |
| PRL/ScLA | cm<sup>−1</sup> | 3.40 | 1.30 | 1.00 | 14.50 | 38.3 | 0.42 |
| PRL/PLA | cm<sup>−1</sup> | 3.36 | 1.07 | 1.21 | 11.37 | 31.9 | 0.40 |
| SRL/PRL | — | 0.82 | 0.12 | 0.31 | 0.99 | 14.4 | 0.46 |
| LRL/PRL | — | 0.18 | 0.12 | 0.01 | 0.69 | 65.5 | 0.46 |
| LRL/SRL | — | 0.25 | 0.26 | 0.01 | 2.26 | 100.5 | 0.18 |

*Descriptive statistics and heritability of phenotypic traits: mean, standard deviation (SD), minimum and maximum values, coefficient of variation (CV) and heritability (H<sup>2</sup>) of image-based and manually measured traits determined at harvest. Full trait names are provided in the Abbreviations table.*

**Fig. 1.**
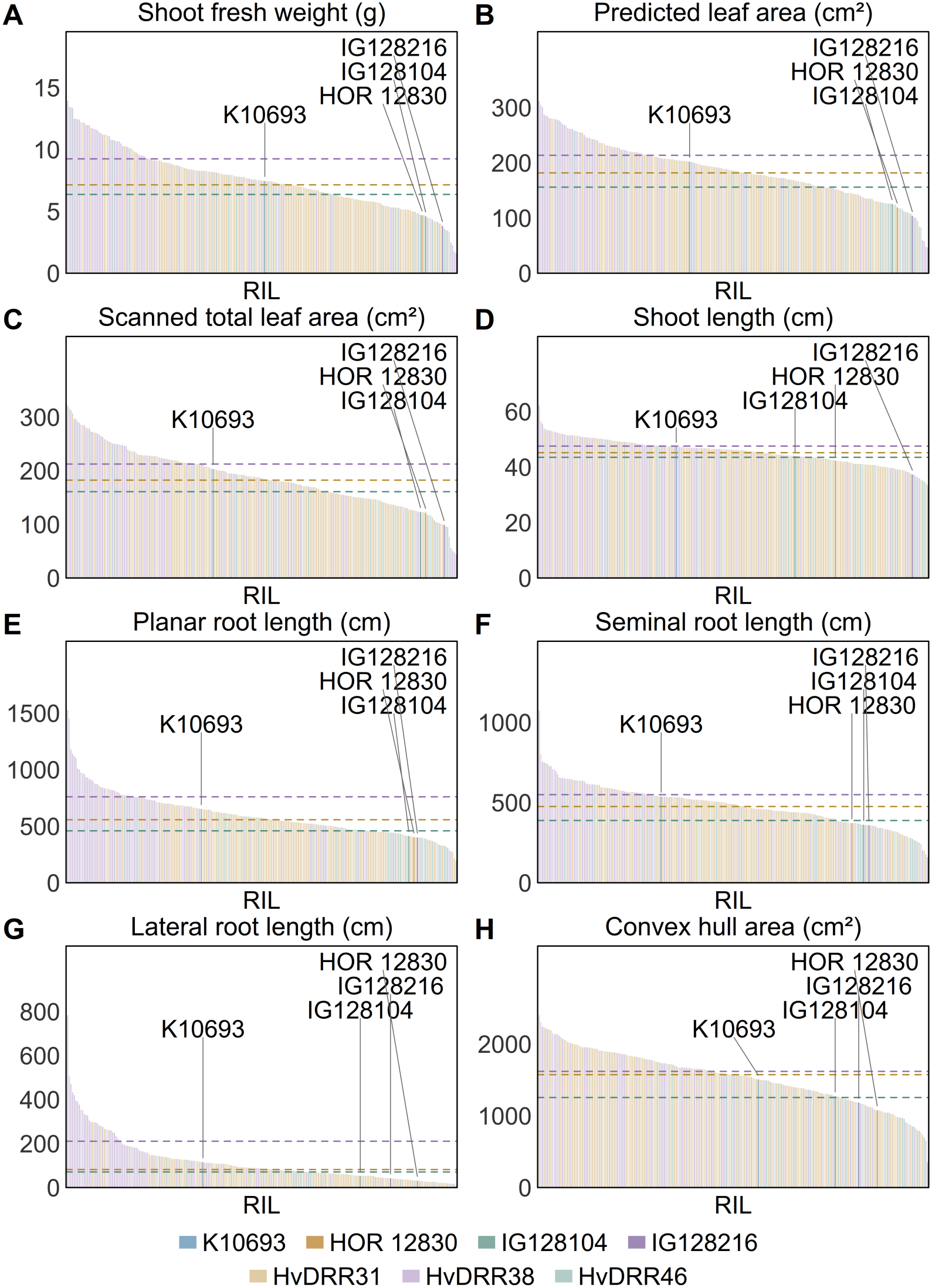
Phenotypic variation in shoot and root traits at harvest (21 days after transplanting, DAT). Bars represent arithmetic means of available plant observations for 229 recombinant inbred line genotypes, ordered from high to low values within each trait. Bar colors indicate subpopulation membership. The four reference genotypes (K10693, HOR 12830, IG128104 and IG128216) are individually colored and labeled in each panel. Dashed horizontal lines indicate equal-weight means of RIL genotype means within each subpopulation. Panels show (A) shoot fresh weight, (B) predicted leaf area, (C) scanned leaf area, (D) shoot length, (E) planar root length, (F) seminal root length, (G) lateral root length, and (H) convex hull area.

Root length traits showed a stronger contrast between variation and heritability. Mean plant-level SRL, LRL, and PRL were 484.43, 122.36, and 606.79 cm, respectively. LRL showed the greatest relative variation (CV = 101.3%) but very low heritability (H^2^ = 0.05). By comparison, SRL was less variable (CV = 29.2%) and had the highest H^2^ estimate among the measured traits (0.53). PRL showed intermediate relative variation (CV = 36.0%) and lower heritability than SRL (H^2^ = 0.26). Mean LRL was 88.46, 210.55, and 74.43 cm in HvDRR31, HvDRR38 and HvDRR46, respectively. RSW averaged 27.61 cm (CV = 23.6%) and had low heritability (H^2^ = 0.14). CHA averaged 1,548.56 cm^2^ (CV = 28.6%), but its H^2^ estimate was near zero (Figure 1E–H; Table 1).

Seminal roots dominated root-system composition, with mean SRL/PRL, LRL/PRL, and LRL/SRL ratios of 0.82, 0.18, and 0.25, respectively. Their CVs were 14.4%, 65.5% and 100.5%, respectively. Despite their contrasting variability, SRL/PRL and LRL/PRL had identical, moderate H^2^ estimates (0.46), whereas LRL/SRL had a lower heritability (H^2^ = 0.18). Mean root-to-shoot ratios were 3.40 cm cm^−2^ for PRL/ScLA and 3.36 cm cm^−2^ for PRL/PLA. Both ratios showed moderate heritability, with H^2^ estimates of 0.42 and 0.40, respectively. RSD averaged 72.99 cm and showed both restricted variation (CV = 4.8%) and a H^2^ estimate near zero. Most roots had reached the bottom of the rhizotrons at harvest, providing a plausible technical explanation for the limited variation in depth at the final measurement. Overall, the observed variation and the moderate heritability of several shoot and root traits supported subsequent QTL analysis.

### Temporal dynamics of shoot and root growth

For the same set of RILs, in addition to the measurements at the date of harvest, temporal phenotyping resolved changes in shoot and root growth. Shoot images were analyzed daily, whereas root images were acquired daily and analyzed every third day (Figure 2). Significant differences among RILs were detected for PLA from 3 to 21 DAT, for PRL and SRL at every assessed date from 4 to 21 DAT, and for LRL at every assessed date from 7 to 21 DAT. CHA and RSW differed among RILs at all eight assessed dates. RSD differences were significant from 4 to 16 DAT but not at 1, 19 or 21 DAT (P < 0.05; Figure S3A; Table S3). Thus, the dates at which differences among RILs were detected varied among traits during these time course phenotyping experiments.

**Fig. 2.**
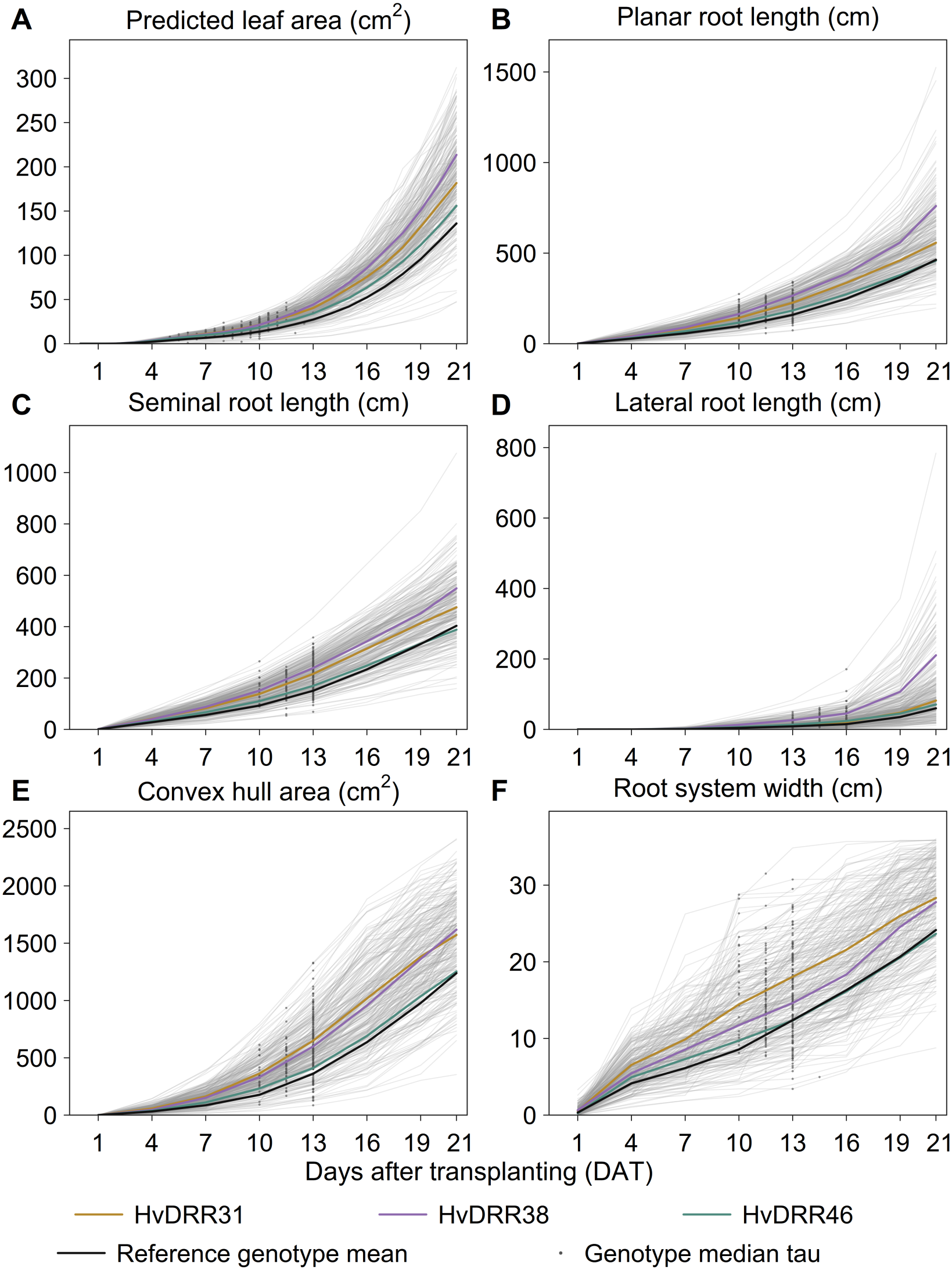
Temporal trajectories of selected shoot and root traits. Panels show (A) predicted leaf area (PLA), (B) planar root length (PRL), (C) seminal root length (SRL), (D) lateral root length (LRL), (E) convex hull area (CHA), and (F) root system width (RSW). Light-gray lines show arithmetic genotype means for 240 genotypes (229 RILs, four reference genotypes and seven other genotypes: Ancap2, CM67, Kharsila, Kombyne, Lakhan, Morex and Sissy). Colored lines show equally weighted RIL means within HvDRR31, HvDRR38, and HvDRR46 (130, 69, and 30 RILs). The black line shows the equally weighted mean of the four reference genotypes. Small filled gray circles mark the median model-selected split date (τ) across available plants within each genotype and trait (see Materials and Methods).

Heritability estimates also changed over time (Figure S3B–H; Table S3). PLA and PRL reached their largest observed H^2^ estimates at 8 and 7 DAT, respectively (0.39 and 0.38), compared with 0.24 and 0.26 at harvest. SRL had its highest estimate at 21 DAT (0.53). In contrast, for LRL H^2^ declined from 0.37 at 10 DAT to 0.05 at 21 DAT, while for RSD H^2^ reached 0.45 at 13 DAT and was near zero at 19 and 21 DAT. RSW estimates fluctuated, reaching 0.32 at 19 DAT before falling to 0.14 at the harvest date. CHA estimates ranged from near zero to 0.22 and were near zero at harvest. H^2^ estimates therefore showed distinct patterns across traits and measurement dates.

Absolute growth showed trait-specific patterns of acceleration and slowing across measurement dates. Absolute growth rates (AGRs) showed faster PLA and PRL growth during 13–21 DAT than during 1–10 DAT (Figure 2A, B; Figure S4; Table S4). Across the three subpopulations, mean AGR_PLA_ increased from 2.0–2.4 (1–10 DAT) to 15.2–21.1 cm^2^ d^−1^ (13–21 DAT), and mean AGR_PRL_ increased from 12.9–18.1 to 34.5–61.8 cm d^−1^ over the same respective periods. Daily AGR_PLA_ increased over time, reaching 23.2–33.6 cm^2^ d^−1^ across the three subpopulations during 20–21 DAT. AGR_PRL_ increased across every successive measured interval in all three subpopulations, with subpopulation means ranging from 40.2 to 100.5 cm d^−1^ during 19–21 DAT. Early PRL growth was dominated by SRL, whereas LRL contributed increasingly later. Mean AGR_LRL_ increased from 0.5– 1.4 cm d^−1^ during 1–10 DAT to 7.2–23.0 cm d^−1^ during 13–21 DAT and reached 12.9–51.7 cm d^−1^ in the final 19–21 DAT interval (Figure 2C, D; Figure S4C, D). AGR_SRL_ increased through 16–19 DAT in all three subpopulations, then declined slightly in HvDRR31 and HvDRR46 while continuing to increase in HvDRR38. HvDRR38 had the highest mean PLA from 11 to 21 DAT and the highest mean PRL at all assessed dates except 4 DAT.

Root traits describing the spatial distribution of the root systems showed distinct temporal patterns, too. CHA increased throughout the experiment. HvDRR31 had the largest mean CHA from 4 to 19 DAT, whereas HvDRR38 was slightly higher at 21 DAT (Figure 2E). However, AGR_CHA_ reached its highest observed mean during 13–16 DAT in HvDRR31 and during 16–19 DAT in HvDRR38 and HvDRR46. (Figure S4E). RSW was defined as the maximum horizontal extent of visible roots. AGR_RSW_ fluctuated across these temporal intervals rather than increasing consistently (Figure 2F; Figure S4F). Among the 229 RIL means, RSW ranged from 0 to 3.3 cm at 1 DAT and from 1.0 to 13.9 cm at 4 DAT, consistent with the RIL differences already detected at these dates. HvDRR31 had the largest mean RSW from 4 to 21 DAT, with HvDRR38 approaching a similar mean at harvest date. AGR_RSD_ reached its highest observed mean during 10–13 DAT in HvDRR31 and HvDRR38 and during 13–16 DAT in HvDRR46, before decreasing to 0.4–1.3 cm d^−1^ across the three subpopulations during 19–21 DAT (Figure S4G; Table S4). This slowing of depth growth was consistent with roots reaching the rhizotron bottom.

Individual-plant growth curves closely followed the observed trajectories, with R^2^ ranging from 0.95 for RSW to 0.99 for SRL (Figure S5; Table S4). For RSD, the area under the fitted trajectory (AUC) over 1–21 DAT had an H^2^ estimate of 0.47 (Table 1; Table S4). AUC was relatively stable when individual observation dates were omitted, with median plant-level relative standard deviations of 0.42–4.02% across the seven traits, whereas curve-derived AGR over 13–21 DAT was more sensitive to these omissions.

Observed-endpoint and curve-derived RGR were compared over the same plant-specific intervals (Figure S6; Table S5). Mean curve-derived RGR_LRL_ was highest (0.286 d^−1^), followed by RGR_PLA_ (0.224), RGR_CHA_ (0.134), RGR_PRL_ (0.122), RGR_SRL_ (0.103), RGR_RSW_ (0.071) and RGR_RSD_ (0.052). Comparisons of RGR_LRL_ included the 266 plants representing 182 RILs with an original RGR estimate. Mean curve-derived RGR_PRL_ and RGR_SRL_ changed little relative to those obtained from observed start and end values over the same plant-specific intervals (0.123 and 0.104 d^−1^). Their H^2^ estimates were also similar between the observed and curve-derived methods (0.321 versus 0.324 for RGR_PRL_ and 0.377 versus 0.375 for RGR_SRL_, respectively; Table S5). H^2^ for RGR_CHA_ increased from 0.110 to 0.285, whereas H^2^ for RGR_RSD_ decreased from 0.483 to 0.449. Curve-derived RGR differed among RILs for PRL, SRL, LRL, CHA, and RSD, but not for PLA or RSW (P < 0.05; Table S5).

Overall, temporal phenotyping captured trait-specific differences among RILs in growth trajectories, growth rates, and heritability, providing additional phenotypes for subsequent genetic analysis beyond those measured at harvest.

### Correlations among endpoint traits, ratio traits, and RGRs

To describe phenotypic associations at the individual-plant level, Spearman rank correlations were calculated among 23 endpoint, ratio, and RGR traits using the original pooled observations from 489 plants, including 427 RIL plants and 62 reference plants grown together with the RILs. The strongest correlations were observed among shoot size traits (Figure 3). SFW, shoot dry weight (SDW), PLA and ScLA were strongly and positively correlated with each other, with correlation coefficients ranging from r = 0.92 to 0.98. These relationships indicate that image-derived leaf area was strongly associated with variation in shoot biomass.

**Fig. 3.**
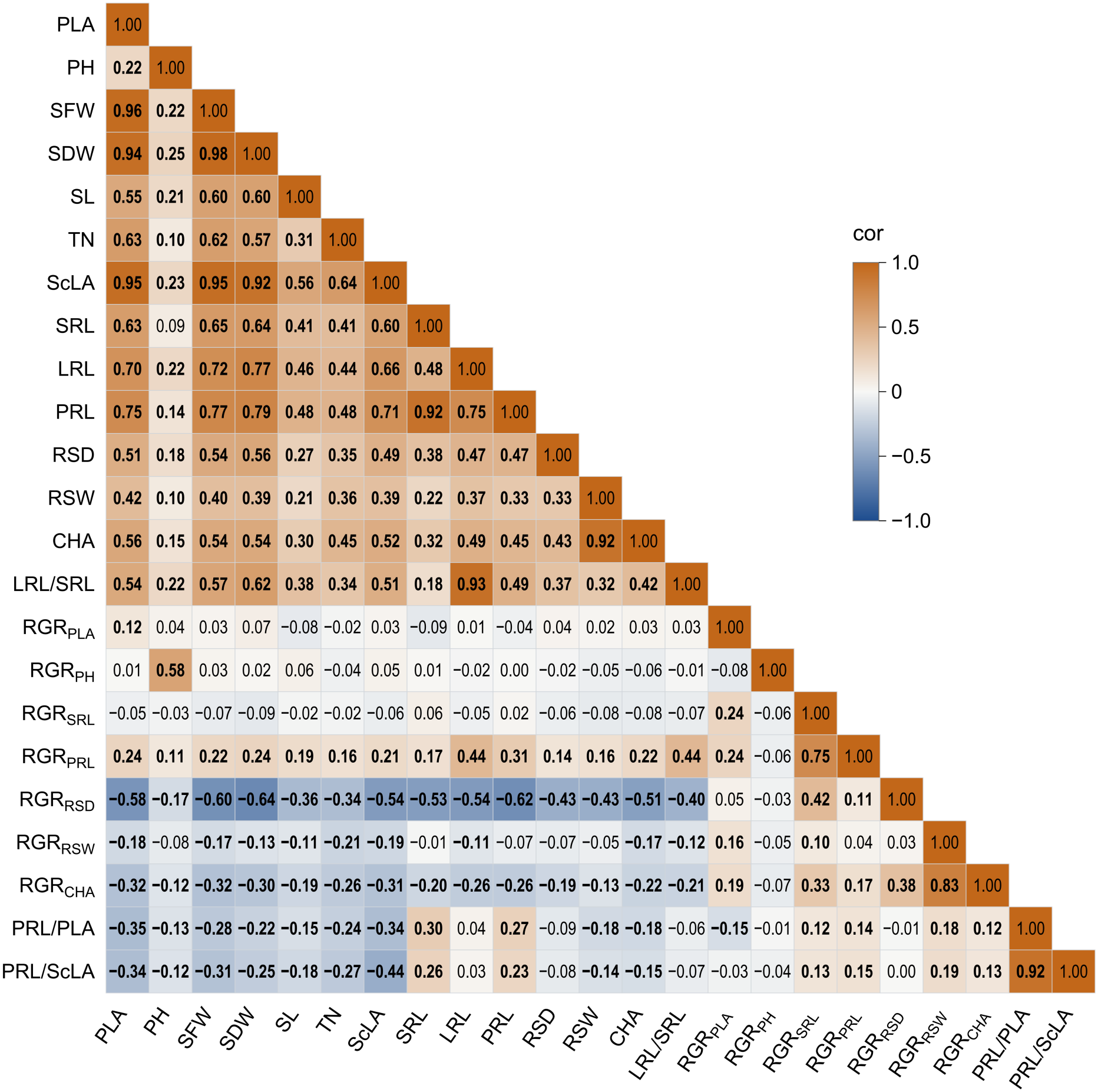
Plant-level Spearman rank correlations among phenotypic traits. All pairwise coefficients are shown in the lower triangle. Bold off-diagonal values have Benjamini–Hochberg-adjusted P < 0.05. Other values are in regular type font. Colors indicate correlation direction and magnitude. Correlations use individual-plant endpoint values and corresponding RGR estimates from 229 RIL genotypes and four reference genotypes. Traits are defined in the abbreviation list.

Positive correlations were also detected among root size and root system architectural traits. PRL was strongly correlated with SRL (r = 0.92) and LRL (r = 0.75), while RSW was strongly correlated with CHA (r = 0.92). Correlations between shoot and root size traits were generally positive but showed more moderate correlation coefficients compared with the correlations among the shoot traits. The strongest shoot-root correlations included SDW with PRL (r = 0.79) and LRL (r = 0.77), SFW with PRL (r = 0.77) and LRL (r = 0.72), and PLA with PRL (r = 0.75) and LRL (r = 0.70).

The derived ratio traits showed partly distinct association patterns. Root-to-shoot ratio 1 (PRL/ScLA) and ratio 2 (PRL/PLA) were highly positively correlated with each other (r = 0.92), which was consistent with the strong correlation between PLA and ScLA. In contrast, their respective correlations with most other shoot and root traits were comparatively weak. Thus, these root-shoot ratios were only weakly associated with overall plant size. LRL/SRL was strongly positively correlated with LRL (r = 0.93) and showed additional positive associations with several endpoint traits (SDW, r = 0.62; PLA, r = 0.54), but these were generally weaker than the correlations observed within the shoot and root size traits.

Associations between RGR and its corresponding endpoint trait were weak to moderate for most traits. The correlations were r = 0.12 for RGR_PLA_–PLA (P_BH_ = 0.009), r = 0.06 for RGR_SRL_–SRL (P_BH_ = 0.188) and r = 0.31 for RGR_PRL_–PRL (P_BH_ < 0.001). Negative correlations were observed for RGR_RSW_–RSW (r = −0.05, P_BH_ = 0.273), RGR_CHA_–CHA (r = −0.22, P_BH_ < 0.001) and RGR_RSD_– RSD (r = −0.43, P_BH_ < 0.001). Among the growth-rate traits, RGR_SRL_ and RGR_PRL_ were strongly correlated (r = 0.75), as were RGR_RSW_ and RGR_CHA_ (r = 0.83). Thus, faster relative expansion of RSW was associated with faster relative expansion of CHA (Table S6).

### QTLs for endpoint and growth-rate traits

QTL analysis was performed separately for each HvDRR subpopulation using adjusted entry means that accounted for between-run and spatial variation, together with the subpopulation-specific single nucleotide polymorphism (SNP) linkage maps. Across the three subpopulations, 15 QTLs were detected for ten traits at the genome-wide 0.10 threshold, and five also exceeded the 0.05 threshold (Table 2). Five QTLs were associated with endpoint traits: three with SL and one each with TN and SRL. Ten QTLs were associated with RGR traits: two each with RGR_PLA_, RGR_PRL_ and RGR_SRL_, and one each with RGR_LRL_, RGR_RSW_, RGR_RSD_ and RGR_CHA_. HvDRR31, HvDRR38 and HvDRR46 contributed five, four and six QTLs, respectively.

**Table 2.**
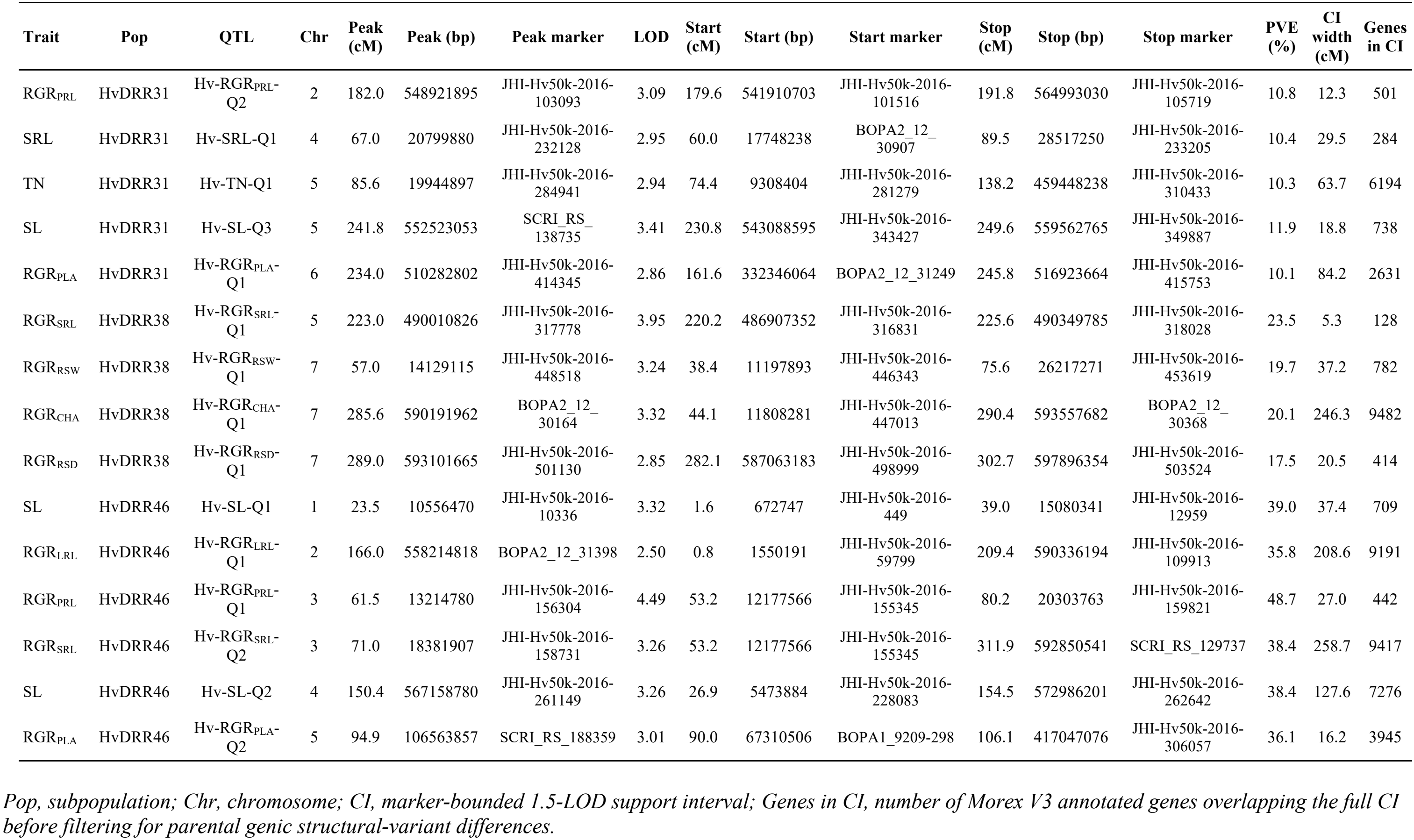
QTLs for shoot and root traits measured at harvest (21 days after transplanting) and for RGR in three barley HvDRR subpopulations.

Two SL-associated QTLs were detected in HvDRR46, on chromosome 1H at 23.5 cM and on 4H at 150.4 cM, explaining 39.0% and 38.4% of the within-subpopulation phenotypic variance, respectively. A third SL-associated QTL was detected in HvDRR31 on 5H at 241.8 cM and explained 11.9% of the variance. A TN-associated QTL in HvDRR31 peaked on 5H at 85.6 cM and explained 10.3% of the variance. RGR_PLA_ QTLs were detected in HvDRR31 on 6H and HvDRR46 on 5H, explaining 10.1% and 36.1% of the variance, respectively.

For endpoint root traits, an SRL-associated QTL was detected in HvDRR31 on 4H at 67.0 cM and explained 10.4% of the variance. RGR_SRL_ QTLs were detected in HvDRR38 on 5H and HvDRR46 on 3H, explaining 23.5% and 38.4% of the variance, respectively. RGR_PRL_ QTLs were detected in HvDRR31 on 2H and HvDRR46 on 3H. The latter explained 48.7% of the variance, the largest percentage of phenotypic variance explained (PVE) among the detected QTLs. An RGR_LRL_ QTL on 2H in HvDRR46 explained 35.8% of the variance. In HvDRR38, RGR_RSW_, RGR_RSD_ and RGR_CHA_ QTLs were detected on 7H at 57.0, 289.0 and 285.6 cM, explaining 19.7%, 17.5% and 20.1% of the variance, respectively. Both endpoint and RGR traits contributed to the detected QTL set, with individual QTLs explaining 10.1–48.7% of the within-subpopulation phenotypic variance (Table 2).

Trait values at individual measurement dates and changes between consecutive measurements were mapped separately to examine whether QTLs were detected at a single date or interval or recurred across multiple dates or intervals. Within each subpopulation, support intervals for the same underlying trait were compared to assess overlap between date-specific trait values and observed interval AGRs, and with previously identified RGR QTLs. For measurements after 4 DAT and intervals ending after 4 DAT, 600 QTL scans across 13 traits yielded 55 logarithms of odds (LOD) peak records for ten traits: 27 for date-specific values, 24 for observed interval AGRs and four for changes in trait ratios. Twenty records exceeded the per-scan genome-wide 0.05 threshold, whereas 35 exceeded only the 0.10 threshold. These records include repeated detections across dates and do not represent 55 independent loci (Figure S7; Table S7).

In HvDRR31, a PLA-associated region on 2H was detected on five consecutive days, from 11 to 15 DAT, with peaks at 182.3–182.6 cM and overlapping support intervals. AGR_PLA_ over 4–5 DAT also mapped to this region. LRL, RSW and CHA yielded interval-AGR signals despite no detections for their daily values within the retained period. In HvDRR38, AGR_SRL_ over 16–19 and 19–21 DAT mapped to overlapping 5H intervals that also overlapped the original RGR_SRL_ QTL, Hv-RGR_SRL_-Q1. AGR_RSW_ and AGR_CHA_ over 16–19 DAT mapped to overlapping intervals near 68 cM on 7H (Table S7).

### QTL detection and candidate genes

For all traits we conducted candidate-gene analysis. Genes overlapping their full 1.5-LOD support intervals were examined using the Morex V3 annotation (Mascher, 2021). Genes were retained as positional candidates when at least one associated genic SV was present or absent between the two parents of the corresponding subpopulation (Table S8).

Across these intervals, 52,134 gene–interval records represented 45,987 unique genes. Parental genic-SV filtering retained 11,002 candidate gene–interval records, corresponding to 10,073 unique candidates and 22,972 differential SV annotation rows. Candidate-set sizes ranged from 56 genes in Hv-RGR_SRL_-Q1 to 2,084 in the broad Hv-RGR_SRL_-Q2 interval. The narrower Hv-SRL-Q1 and Hv-RGR_PRL_-Q1 intervals retained 114 and 185 candidates, respectively (Table S8).

Among the 10,073 unique candidates, 929 occurred in two QTL intervals, and none occurred in three or more. Within the same subpopulation, shared candidates connected RGR_PRL_ and RGR_SRL_ in HvDRR46 (185 genes), RGR_RSW_ and RGR_CHA_ in HvDRR38 (250 genes), and RGR_CHA_ and RGR_RSD_ in HvDRR38 (90 genes). A further 404 candidates were shared across subpopulations: 84 between RGR_PRL_ in HvDRR31 and RGR_LRL_ in HvDRR46, 81 between SRL in HvDRR31 and SL in HvDRR46, and 239 between TN in HvDRR31 and RGR_PLA_ in HvDRR46. No candidates were shared between QTLs for the same trait (Table S9).

Specific shared candidates included HORVU.MOREX.r3.3HG0224690, annotated as a pectin lyase-like superfamily protein, within Hv-RGR_PRL_-Q1 and Hv-RGR_SRL_-Q2 in HvDRR46. Another shared candidate was HORVU.MOREX.r3.7HG0733910, annotated as LONGIFOLIA 1, within Hv-RGR_CHA_-Q1 and Hv-RGR_RSD_-Q1 in HvDRR38. Across subpopulations, HORVU.MOREX.r3.4HG0339430, annotated as a growth-regulating factor, was retained in both Hv-SRL-Q1 in HvDRR31 and Hv-SL-Q2 in HvDRR46. These genes passed the parental-SV filter for both associated intervals. Their shared membership identifies candidates for both traits but does not establish a shared causal gene or pleiotropic effect (Table S9).

### Co-localization of HvDRR QTLs with previously reported barley root and seedling-growth loci

The HvDRR QTLs overlapped published loci for root, shoot and seedling-growth traits in the Morex V3 coordinate framework (Figure 4; Table S10).

**Fig. 4.**
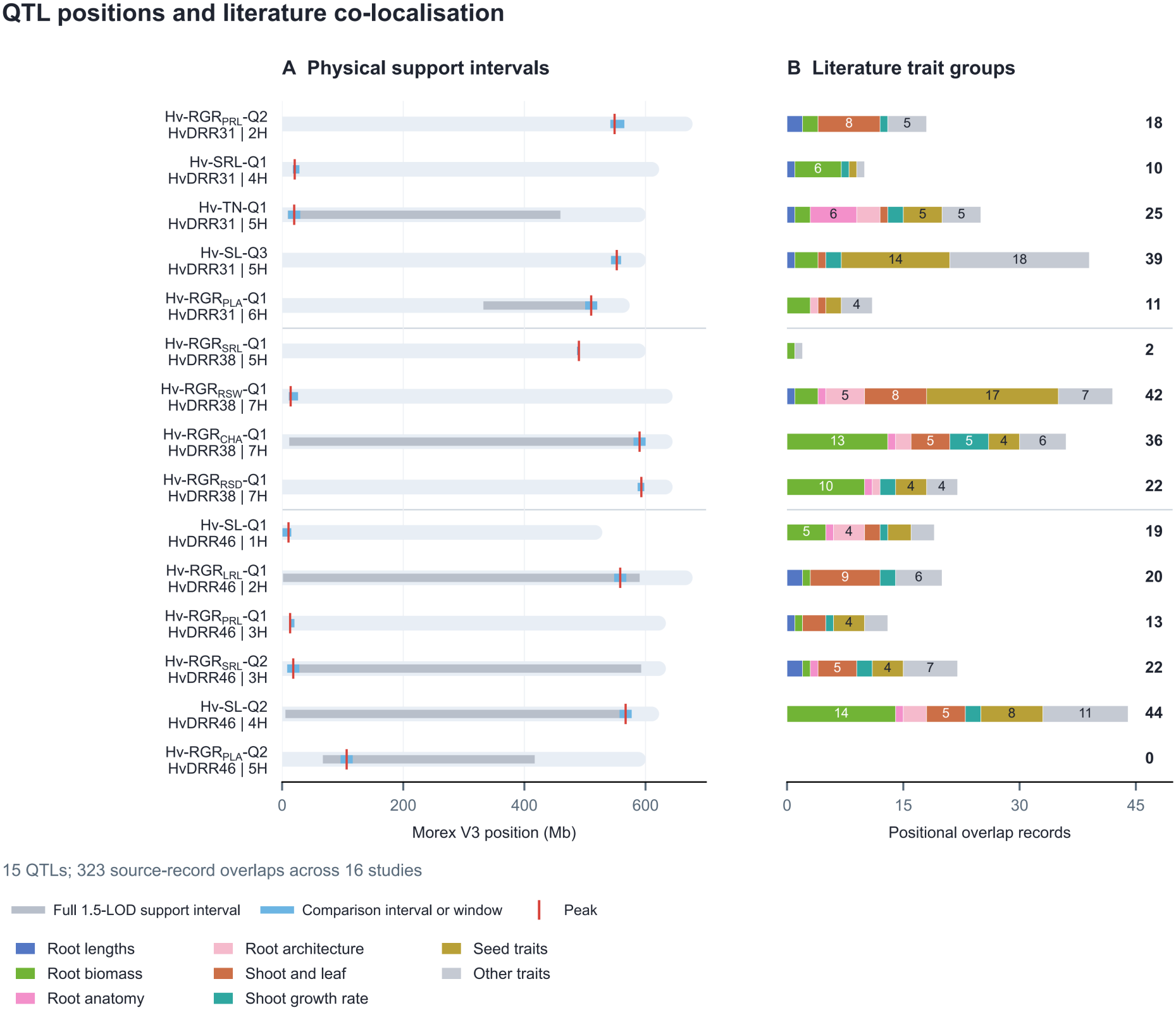
Physical support intervals and literature co-localization of QTLs detected using adjusted entry means. (A) Each row shows one QTL on a common Morex V3 physical scale, ordered by subpopulation and chromosome. Pale blue-gray background bars indicate chromosomes, gray segments indicate full marker-bounded 1.5-LOD support intervals, blue segments indicate literature comparison regions, and red ticks indicate associated peak-marker positions. Eight QTLs used complete support intervals. Seven with spans exceeding 100 Mb or 20% of chromosome length used peak-centered ±10 Mb windows clipped to chromosome boundaries. (B) The corresponding 323 positional overlap records with published loci, grouped by published trait. Literature trait groups are defined in the color key.

Comparing the QTL regions with catalog of published loci assigned to Morex V3 from 16 published studies (Figure 4; Table S10). Fourteen of the 15 QTLs had at least one published locus. The largest counts occurred for Hv-SL-Q2 (44 records), Hv-RGR_RSW_-Q1 (42), Hv-SL-Q3 (39) and Hv-RGR_CHA_-Q1 (36). No overlap was found within the peak-centered comparison window of Hv-RGR_PLA_-Q2. Eight QTLs were compared using complete 1.5-LOD support intervals and seven using the specified ±10 Mb windows for broad intervals.

The overlaps involved both related and different trait classes. Hv-SRL-Q1 intersected root-system-depth records from Jia *et al*. (2019) and root-biomass records from Ogrodowicz *et al*. (2023). Hv-RGR_RSW_-Q1 intersected root-system-depth records from Jia *et al*. (2019) and records for root crossings, root diameter and root volume from Siddiqui *et al*. (2024). The Hv-SL-Q2 comparison window intersected root-spreading-angle records from Jia *et al*. (2019) alongside plant-height records from Ogrodowicz *et al*. (2023). The Hv-RGR_PRL_-Q2 interval intersected the first-leaf-width locus reported by Cabeza *et al*. (2025) and root- and shoot-length records from Slawin *et al*. (2024) (Figure 4; Table S10).

## Discussion

### Growth trajectories provide additional traits which complement destructive endpoint measurements

Size at harvest reflects growth that occurred over preceding developmental stages, but it does not necessarily capture all genetic associations detectable during organ development. Although 15 of the 17 harvest traits differed significantly among RILs (Table S2), continued phenotypic monitoring showed that the timing of detectable differences varied among traits (Figure S3A). The additional value of temporal phenotyping therefore lies in connecting endpoint size to the processes that produce it. In barley, Neumann *et al*. (2017) identified three genomic regions associated with both late image-derived biomass proxy and destructively measured biomass at harvest, alongside associations detected earlier in development that were not detected for harvest. Sharing loci between late projected leaf area and harvest dry weight was also reported in canola by Knoch *et al*. (2020). These findings show that some genomic regions associated with biomass at harvest were also associated with shoot traits measured before harvest by imaging. In barley, repeated imaging also revealed associations at earlier growth stages that were not detected for fresh weight at harvest. This distinction is also relevant to root systems, where size at harvest integrates the elongation of different root classes and the expansion of their spatial extent (Figures 1E–H and 2B–F).

Endpoint size measured at harvest integrates the size already attained at the start of the observation interval and subsequent growth occurred during this interval. RGR describes the average change in size per unit time and per unit size already present between the start and end of the interval. A larger endpoint size of an organ therefore does not imply faster growth in relative terms during the interval considered. Consequently, endpoint size alone does not fully reflect variation in growth rates (Figure 3).

We retained the original time interval windows to compare RGR calculated from observed endpoints with RGR derived from longitudinal growth models fitted over the full observation period. Predictions from each fitted curve were evaluated at the same endpoint dates as the observations, allowing the influence of the calculation method to be assessed within a common interval for each plant. The paired comparison included 266 plants representing 182 RILs for LRL, for which original RGR estimates were available, and all 427 plants for the other traits. Mean RGR and H^2^ estimates were similar between both methods for PRL and SRL, whereas some estimates changed more substantially for PLA, CHA and RSD, without a consistent increase in H^2^. The effect of the calculation method thus depended on the trait and its growth pattern. In tomato, RGR profiles calculated over the same intervals between successive imaging dates differed when derived from observed versus spline-smoothed projected shoot area (Brien *et al*., 2020). A close fit to an entire trajectory does not ensure that a derived growth metric will retain the same H^2^ estimate. Accordingly, the original transition date (see Material and Methods) is best retained as a model-selected partition date and may not correspond to a physiological transition reflecting the actual onset of exponential growth (Figures S5 and S6; Table S5).

QTL analysis also illustrated the complementary value of interval RGR. Ten of the 15 detected QTLs concerned RGR (Table 2), supporting its contribution of additional phenotypic information for mapping. In the present study, the support intervals of detected RGR QTLs did not overlap those of detected endpoint-trait QTLs within the same subpopulation, indicating that growth-rate phenotypes revealed additional associations beyond those detected using endpoint traits alone (Table 2).

### Growth processes and the interpretation of QTL interval overlap

Positional relationships among root-trait QTLs should be interpreted in terms of the developmental processes represented by each measurement. Seminal roots accounted for most of the visible root length in seedlings, so variation in their elongation could influence cumulative root length and other measures of root growth. Positional overlap of Hv-SRL-Q1 with published QTL intervals for root depth and root biomass (Jia *et al*., 2019; Ogrodowicz *et al*., 2023) provides a basis for examining this hypothesis (Figure 4; Table S10). These traits nevertheless capture different aspects of development: depth also depends on root orientation, while biomass depends on root thickness and tissue properties. A shared contribution to root growth can therefore make the same genomic region relevant to several traits without making those traits developmentally equivalent.

Comparisons of dynamic traits within subpopulations illustrate both the potential and the limits of this reasoning. In HvDRR46, the RGRPRL and RGRSRL peaks were approximately 5.2 Mb apart, consistent with the substantial contribution of seminal-root growth to total planar root length growth. However, the RGR_SRL_ support interval covered most of chromosome 3H and could not establish that the two signals arose from the same locus. In HvDRR38, the RGR_CHA_ and RGR_RSD_ peaks were approximately 2.9 Mb apart, motivating a test of whether they influence a common process underlying expansion of the root-system envelope and its vertical extent. By contrast, the RGR_RSW_ and RGR_CHA_ peaks were approximately 576 Mb apart, so overlap between their broad intervals provides much weaker evidence of a shared local effect. No support-interval intersection was observed between detected root and shoot QTLs within a subpopulation; the present mapping therefore did not resolve their possible shared growth relationships into a shared locus (Table S11).

Several published associations were located close to our QTL peaks and provided more specific hypotheses than broad interval overlap alone (Abdel-Ghani *et al*., 2019; Ogrodowicz *et al*., 2023). The Hv-RGR_PRL_-Q2 peak was only 298 bp from the mapped marker representing QTL-2H-7, which concerned maximum root length, root dry weight, root thickness, root volume, shoot dry weight and total biomass in an independent barley panel (Abdel-Ghani *et al*., 2019). The Hv-RGR_PRL_-Q1 peak lay 13.8 kb from a SNP associated with root biomass under field conditions, while the Hv-TN-Q1 peak lay 15.4 kb from a SNP associated with both root biomass and grain number per spike (Ogrodowicz *et al*., 2023). These relationships identify specific regions for testing links between early root-length growth, tillering, and later plant performance. The distances refer to mapped literature markers or associated SNPs, rather than independently resolved causal variants. In particular, the broad support interval of Hv-TN-Q1 means that close marker proximity alone cannot establish pleiotropy or a shared causal allele. Accurate Morex V3 coordinates improve positional comparison but do not increase the recombination information underlying the QTL intervals (Table S10).

### QTL detection and overlap with previous HvDRR studies

Mapping 26 early root and shoot traits identified 15 QTLs, whose detection should be interpreted in relation to mapping power, analytical design and developmental stage. Previous studies of grain traits, flowering time, plant height, and flag-leaf size collectively reported 22, five and four main-effect QTL detections in HvDRR31, HvDRR38 and HvDRR46, respectively (Shrestha *et al*., 2022; Cosenza *et al*., 2024; Lapasiya *et al*., 2026). These totals count detections for individual traits within subpopulations, rather than independent causal loci, and the larger totals reported across all 45 HvDRR subpopulations are not directly comparable with our three-subpopulation total. Limited sample sizes within subpopulations may have reduced power to detect small effects. Our analysis also retained only the highest threshold-exceeding peak on each chromosome, limiting the reporting of additional linked QTL compared with the multiple-QTL models used in those studies. Differences in phenotypic precision and our focus on growth traits during the first 21 DAT may further contribute to differences in detection.

Detectability also varies among traits within the same genetic material. Gao *et al*. (2026), for example, reported no significant biparental QTL for photosynthetic traits in HvDRR31, illustrating that low detection can also occur under field conditions. This does not explain the present QTL count directly but shows why counts need to be interpreted for the particular trait, population, and study design. All 15 QTLs in the present study exceeded the per-scan genome-wide threshold of α = 0.10, and five also exceeded α = 0.05. The detection count therefore cannot be explained simply by an unusually stringent threshold or taken as evidence of simpler genetic control of early growth (Table 2).

Comparisons with field traits measured in the same HvDRR subpopulations placed the seedling loci detected in our study in a broader developmental context. In HvDRR31, Hv-RGR_PRL_-Q2 overlapped with published support intervals for grain width, thousand-grain weight, and flowering time, while Hv-TN-Q1 and Hv-SL-Q3 overlapped the same published grain-width interval (Shrestha *et al*., 2022; Cosenza *et al*., 2024; Table S11). The corresponding peaks were 30.3–465.1 Mb apart, so these intersections do not directly demonstrate shared causal alleles. They nevertheless provide candidate regions for testing whether early root or shoot growth is connected to later agronomic performance in the same genetic material.

### Candidate genes suggest testable developmental hypotheses

Candidate-gene analysis can generate testable developmental hypotheses within QTL intervals. Hv-RGR_SRL_-Q1, which had the narrowest physical 1.5-LOD support interval among the 15 detected QTLs, provides a focused example. Its 3.44-Mb interval contained 128 annotated genes, of which 56 were retained by screening for parental SV differences. Their annotations suggest auxin-related regulation and cell-wall metabolism as possible contributors to variation in seminal-root growth. Among the 56 genes retained by the parental SV screen, HORVU.MOREX.r3.5HG0494040 and HORVU.MOREX.r3.5HG0494030 were annotated as auxin-efflux carrier components, although the latter has a low-confidence gene model. In barley, mutations in HvPIN1a reduced root growth, shortened the apical meristem and disrupted vascular patterning, providing a functional precedent for prioritizing auxin transport in the interpretation of this QTL (Fusi *et al*., 2024). The specific identities and functions of the two positional candidates nevertheless remain unresolved. The SAUR-like gene HORVU.MOREX.r3.5HG0494530 provides a complementary hypothesis involving auxin-responsive cell expansion: in Arabidopsis, SAUR19 and related proteins can inhibit PP2C-D phosphatases and promote plasma-membrane H^+^-ATPase activity, thereby facilitating cell expansion (Spartz *et al*., 2014). The putative UDP-glucose 4-epimerase HORVU.MOREX.r3.5HG0494810 offers a further candidate mechanism, as Arabidopsis UGE2 and UGE4 contribute to cell-wall galactose metabolism and root growth (Rösti *et al*., 2007). Intronic SV differences in the auxin-efflux candidates and SV differences annotated in the 5′ untranslated regions of the SAUR-like and epimerase genes provide targets for testing effects on transcript processing or expression. Together, these observations motivate the hypothesis that variation in auxin distribution, cell expansion or cell-wall carbohydrate metabolism contributes to differences in seminal-root RGR over the measured interval (Table S8).

Structural and positional evidence also prioritizes candidates whose roles in root growth would still need further clarification. A parental difference in a deletion call spanning the entire F-box gene HORVU.MOREX.r3.5HG0494930 warrants validation, while the receptor kinase gene HORVU.MOREX.r3.5HG0495010 lies approximately 4.6 kb away from the peak marker and has SV differences in its 5′ untranslated region. The QTL interval also contains markers previously associated with root network width under control conditions and with the polyethylene glycol (PEG)-to-control ratio of the root-to-shoot fresh-weight ratio in an independent barley panel (Khodaeiaminjan *et al*., 2023). These associations extend the phenotypic context of the region to root-system spread and the response of relative root and shoot fresh mass to osmotic stress, but do not establish a shared causal gene. Validating the parental variants and examining candidate expression in young roots would help prioritize these genes for functional tests of their contribution to seminal root growth (Table S10).

### Conclusions and outlook

We conclude that temporal, non-invasive phenotyping of 229 barley recombinant inbred lines reveals uncharacterized phenotypic variation which is not captured by endpoint measurements alone. We identified 15 QTLs for shoot and root morphological and biomass traits, including the novel genomic region Hv-RGR_PLA_-Q2. Our results highlight how non-destructive imaging can capture distinct growth trajectories and uncover candidate genes underlying coordinated root and shoot development.

Future studies should extend the combination of temporal imaging and destructive harvest measurements used here to later developmental stages and field conditions in the same genetic material. This would test whether differences in early root and shoot growth persist during development and are associated with later biomass and agronomic performance. Increasing replication across experiments and environments would improve the precision of genotype estimates and help assess the consistency of these relationships.

Comparing QTL effects across developmental stages would help determine whether regions associated with early growth also contribute to later phenotypes. Regions with nearby QTL peaks for developmentally related traits should be priorities for fine mapping with additional recombinant genotypes, to help distinguish pleiotropy from linkage. Parental SVs should be validated, followed by tests of their effects on candidate-gene expression and growth using near-isogenic material or targeted genetic modifications.

## Materials and Methods

### Plant materials and genotyping

For this study, we used the previously developed *Hordeum vulgare* HvDRR mapping population (Stich, 2009; Weisweiler *et al*., 2019; Casale *et al*., 2022). Fifth selfing generation RILs were genotyped with the 50K iSelect SNP array (Bayer *et al*., 2017) and linkage maps were assembled previously (Casale *et al*., 2022). Based on contrasting root and shoot phenotypic traits of the respective parents (Junker-Frohn *et al*., 2026), we selected HvDRR31 (IG128216 × Lakhan), HvDRR38 (HOR12830 × CM67), and HvDRR46 (Kharsila × Kombyne) subpopulations. The subpopulation-specific linkage maps were used for the QTL analyses in our study. Genomic structural variants in the 23 HvDRR parental lines were identified using short-read whole-genome sequencing and the Morex V3 reference genome (Weisweiler *et al*., 2022).

### Experimental setup and phenotyping

Seeds were germinated in Petri dishes between two layers of filter paper for 48 hours in the dark at 22°C. For each genotype, germinated seeds of typical size and radicle length were selected for transplanting. Then seedlings were transplanted into rhizotrons, one seedling in each rhizotron. The day of transplantation was defined as 0 DAT. Plants were grown in rhizotrons (80 × 40 × 5 cm) using the GrowScreen-Rhizo 3 phenotyping platform (described in detail in Junker-Frohn *et al*., 2026). Three independent screening experiments, referred to as runs 1–3, were conducted in November 2023, January 2024 and February 2024, respectively. Each run was conducted under long days (16 h light, 8 h darkness). Photosynthetic photon flux density, air temperature, and relative humidity were recorded every 10 min at 16 sensor stations distributed across the phenotyping platform (Table S1 and Figure S1). The experimental runs included in total 427 plants representing 229 recombinant inbred lines: 130 RILs from HvDRR31, 69 from HvDRR38 and 30 from HvDRR46. All runs were conducted using a modified augmented design, in which each RIL was grown with two initial replicates per run in a randomized layout (Figure S8). We included four reference genotypes (K10693, HOR 12830, IG128104 and IG128216), with six, ten, and four initial replicates per genotype in runs 1, 2, and 3, respectively. Reference plants were used to adjust for differences among runs. Possible positional effects were included in the mixed model to account for spatial variation.

Images of leaves and roots were acquired and analyzed as described previously (Junker-Frohn *et al*., 2026). Digital traits comprised PLA and plant height at each of 21 dates and PRL, SRL, LRL, CHA, RSW, and RSD at 1, 4, 7, 10, 13, 16, 19, and 21 DAT (Figure S3; Table S3; Supplementary Data 1). Destructive phenotypic data were collected at 21 DAT which included manually measured SL, TN, ScLA (using Leaf Area Meter LI-3100C, LI-COR Biosciences, USA), and SFW. Shoot samples for SDW were placed in an oven at 50°C until constant weight was reached. The harvest analysis included 17 traits (Table 1 and Table S2), comprising the eight image-derived traits listed above, four measurements collected at harvest (SL, TN, ScLA, and SFW), and five calculated ratios (PRL/ScLA, PRL/PLA, SRL/PRL, LRL/PRL, and LRL/SRL).

### Statistical modeling and heritability calculation

Plants (55 out of 482, 11.4%) were excluded from analysis based on visual inspection and annotation of abnormal development (growth arrest, physical damage, or suspected infection). Overall and population means at harvest were calculated from unadjusted plant-level observations. RIL means were weighted according to replication level. For each trait and DAT, a run-specific offset was calculated as the pooled mean of all reference plants across all three runs minus the corresponding mean of the reference plants within each run:

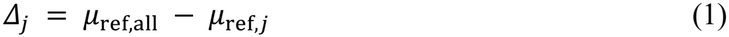

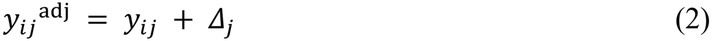

Here, *i* denotes the plant and *j* denotes the experimental run. *μ*_ref,all_ and *μ*_ref,*j*_ denote the pooled reference-plant mean across all runs and the reference-plant mean within run *j*, respectively. The offset Δ_*j*_ was added to each unadjusted observation *y*_*ij*_ in run *j*, including reference plants, to obtain its reference-adjusted value *y*_*ij*_^adj^.

The adjusted data were analyzed using linear mixed-effects models fitted by restricted maximum likelihood (REML) using the lmer function in the R package lme4:

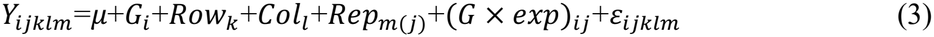

Here, Y_ijklm_ is the reference-adjusted phenotypic value, μ the overall mean and G_i_ the fixed effect of genotype i. Row_k_ and Col_l_ are random row and column effects, Rep_m(j)_ is the random replicate effect nested within experiment, (G×exp)_ij_ is the random genotype-by-experiment interaction and ε_ijklm_ is the residual error. Estimated marginal means for genotype were computed as the adjusted entry means (AEMs) for QTL mapping.

Reference-adjusted AEM models were fitted with lme4, and genotype estimated marginal means were extracted with emmeans. Raw-scale mixed-model analyses used lme4 2.0-1, with lmerTest 3.2.1 and pbkrtest 0.5.5 functions for the harvest population analyses (Figure S9, Table S12).

Differences among RILs were assessed by analysis of variance (ANOVA), using a partial F test to compare nested fixed-effect linear models for each trait measured (Table S2; Figure S3; Table S4; Table S5). Population effects were assessed separately using a REML mixed model. The joint population effect was tested using a Kenward–Roger F test (Table S2).

Variance components for H^2^ estimation were obtained by REML using a similar model with genotype treated as a random effect. Heritability (H^2^) was calculated as:

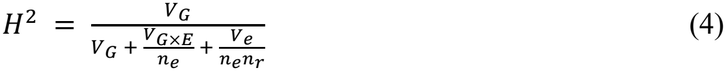

Here, V_G_ is genotypic variance, V_G×E_ was genotype-by-experiment variance and V_e_ is residual variance. The quantities n_e_ and n_r_ denote the mean number of runs per genotype and the mean number of plants per observed genotype-by-run combination, respectively. Daily and growth-curves derived H^2^ estimates used the same model structure (Table S3; Table S4; Table S5).

### Computation of RGR

For each plant and trait, we devised a procedure by which a transition day (τ) between fitted linear and exponential portions of the growth trajectories was identified. Candidate τ values were restricted to time points leaving at least three observations at either side (earlier or later intervals) of the growth trajectory. For each candidate τ, trait values at or before τ were fitted with a linear model, whereas values from τ onward were fitted with an exponential model. The two segments were fitted independently without a continuity constraint, and the observation at τ was included in both segments:

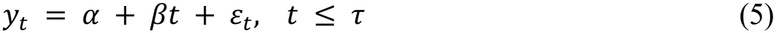

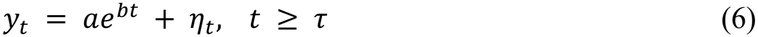

where y with subscript t is the trait value at time t, α is the intercept of the linear portion, β is the slope of the linear portion, a and b are the independently fitted scale and growth coefficients of the late exponential segment, and ε and η are residual errors for the two portions. For each candidate τ, the residual sum of squares was calculated as:

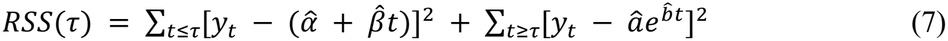

The candidate transition date with the lowest RSS(τ) was selected separately for each plant and trait.

RGR was calculated over the selected plant- and trait-specific interval. For plant i, RGR was calculated as follows (Poorter, 1989):

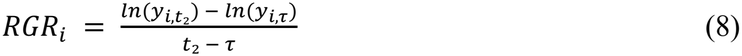

Here, y at t_2_ and y at τ are the observed individual-plant trait values at the last available positive measurement date and at the selected transition date, respectively. This calculation generated one original RGR value per plant and trait. The original raw-scale values were retained for the pooled correlation analysis and the RIL method comparisons. For QTL mapping, the same segmented procedure had instead been applied to the reference-adjusted time series before fitting genotype AEMs, as described above. Whole-trajectory curve-derived RGRs were used only in the method comparisons described below. For the RIL subset, summaries for this procedure are reported in Figures S10–S13 and Supplementary Data 2.

### Growth-curve fitting

Growth curves were fitted separately to each plant. Using the minimum leave-one-observed-date-out prediction root mean squared error (RMSE), we selected two models.

A power model:

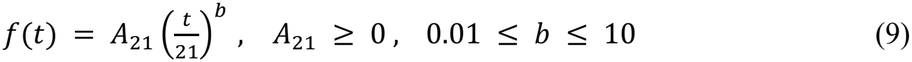

Here, *A*_21_ is the predicted trait value at 21 DAT and *b* is the growth exponent. The selected RSD model was the monotone quadratic:

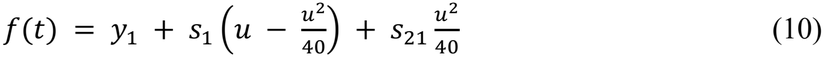

Here, *u* = *t* − 1, *y*_1_ is the predicted depth at 1 DAT, and *s*_1_ and *s*_21_ are the slopes at 1 and 21 DAT, respectively. The parameters *y*_1_, *s*_1_ and *s*_21_ were constrained to be non-negative.

### Absolute growth rates and area under the curve

Absolute growth rate (AGR) was calculated from observed measurements as [y(t_2_) − y(t_1_)]/(t_2_ − t_1_), where y(t) is the observed value of the corresponding trait at t DAT. Each plant contributed 20 consecutive daily intervals for PLA and seven measured intervals for each root trait (Figure S4; Table S4). Early and late time points used for AGR calculations were additionally summarized over 1–10 and 13–21 DAT.

The 14 observed early- and late-AGR descriptors (seven traits and two periods) were analyzed using the overall RIL ANOVA and H^2^ procedures described above (Table S4). The area under each fitted trajectory was calculated as

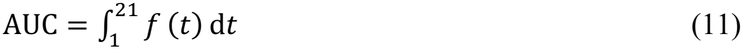

### Correlation analysis

Spearman rank correlations were calculated from unadjusted observations of RIL and reference plants, using pairwise complete observations with the Hmisc::rcorr function. Two-sided P values were jointly adjusted using the Benjamini–Hochberg procedure. Pairwise sample sizes and correlation statistics are provided in Table S6.

### QTL analysis

For each subpopulation, single-QTL genome scans were performed for 26 traits using R/qtl version 1.74 (Broman *et al*., 2003; Broman and Sen, 2009). The genotype preprocessing treated heterozygous calls as missing. Genotype probabilities were computed at 1-cM steps with a genotyping error probability of 0.01 and the Haldane map function. Scans used Haley–Knott regression (scanone, method=“hk”). Genome-wide thresholds were estimated separately for each trait–subpopulation scan from 10,000 permutations. QTLs were reported at α = 0.10, with additional scans for α = 0.05 (Churchill and Doerge, 1994). The 1.5-LOD support interval was extracted and expanded to the nearest flanking markers (Lander and Botstein, 1989; Broman and Sen, 2009). PVE was estimated.

### Time-resolved QTL mapping

Daily QTL mapping considered 12 measured temporal traits, including PLA, PH, SRL, LRL, PRL, RSD, RSW and CHA, together with SRL/PRL, LRL/PRL, LRL/SRL and PRL/PLA. PLA and PH were available daily from 0 to 21 DAT, and root traits and ratios at 1, 4, 7, 10, 13, 16, 19, and 21 DAT. Each date was analyzed separately as explained above. Adjacent-interval AGRs for the eight base traits were calculated from paired observed, reference-adjusted values divided by the actual elapsed days. Adjacent-interval changes in the five ratios were calculated analogously and reported as ratio change rates. Each peak was counted separately for its trait, date or interval, subpopulation and chromosome. Comparisons among repeated detections and between interval-AGR peaks and endpoint or RGR QTLs used complete 1.5-LOD support intervals within the same subpopulation and chromosome. Each trait ratio was first calculated for individual plants from the unadjusted component values. The resulting ratios were then adjusted for run effects using the reference-based procedure described above.

### Comparison with published QTLs

Published barley QTL and marker–trait association records were harmonized to the Morex V3 reference while retaining original marker identifiers, traits, populations, treatments, genetic positions, interval definitions, and source-specific record identifiers (Table S10). Physical positions of reported peak, nearest and flanking markers were retrieved from the Hutton Morex V3 marker lookup. For IBSC_v2 SNPs reported by Ogrodowicz *et al*. (2023), flanking sequences from the unmasked Ensembl Plants release 49 reference were aligned against all nuclear Morex V3 pseudomolecules and the unplaced sequence using BLASTN 2.17.0+. A position was accepted only when exactly one genomic locus satisfied the alignment criteria of at least 99% sequence identity and 95% query coverage, the SNP base could be projected through the alignment, and the reference alleles were consistent. SSR markers required exact full-length primer matches defining a unique inward-facing product of 50–1,000 bp. DArT markers without probe sequences were connected through documented marker-containing contigs to published Morex V3 placements. Records with unresolved assembly assignments or unsupported coordinates were excluded from the comparison. For the present-study QTLs, literature comparisons used complete 1.5-LOD physical intervals unless their span exceeded 100 Mb or 20% of the chromosome length. Broad intervals were compared using peak-centered ±10 Mb windows clipped to the chromosome boundaries. Eight of the 15 QTLs used complete support intervals and seven used the local windows. Candidate-gene searches used the full support interval. A positional overlap required at least one shared base on the same chromosome. Each present-study QTL and literature source-record pair was counted once, and intersecting segments were merged to calculate covered bases (Figure 4; Table S10). QTLs reported for HvDRR31, HvDRR38 and HvDRR46 by Shrestha *et al*. (2022), Cosenza *et al*. (2024) and Lapasiya *et al*. (2026) were compared using complete published and present-study support intervals on Morex V3 (Table S11).

### Candidate gene identification and annotation

Genes whose annotated physical coordinates overlapped the 15 1.5-LOD support intervals (Table 2) were retrieved from the Morex V3 GFF3 annotation (Mascher, 2021). The genes were matched by gene ID to the gene-associated SV derived from parental genotypes (Weisweiler *et al*., 2022). For each QTL, a gene was retained when at least one associated SV had contrasting binary states between the corresponding parents. Each unique Morex V3 gene ID was counted once per QTL interval, and once across all intervals when reporting distinct genes. Shared candidates were identified by intersecting the SV-filtered gene lists for individual QTLs. Comparisons were classified by subpopulation and trait. The multiplicity of each gene across intervals was recorded, distinguishing all positional interval genes from the subset retained by the SV filter (Table S9).

## Supporting information

All Supplementary Figures

## General

We thank Jonas Lentz, Anna Galinski, Carmen Müller, Bernd Kastenholz, Ann-Katrin Kleinert, and Silvia Braun for their assistance with the experiments. We also thank Mark Müller-Linow and Constantin Eiteneuer for their contributions to the image analysis workflow and associated software, and Beate Uhlig, Katharina Wolter-Heinen, and Marina Heinen for greenhouse management and advice on plant protection. We are grateful to Jens Wilhelm, Patrick Sieben, Simon Hüning, Alexander Putz, and Sascha Adels for providing technical support during its operation.

## Author contributions

S.J. designed and conducted the experiments, analyzed the data, and wrote the manuscript. K.A.N. and H.L. contributed to the experimental design, advised on data processing and revised the manuscript. L.V.J.-F. and A.S. advised on data processing and revised the manuscript. B.S. provided the experimental materials, advised on data analysis, and helped write and revise the manuscript. F.F. co-designed the experiments, contributed to data analysis and results interpretation, as well as provided help in writing and revising the manuscript.

## Data Availability

Individual-plant temporal phenotypic observations, observed absolute growth rates, fitted curve parameters and relative growth rate source values are provided in Supplementary Data 1. Split-date and relative growth rate diagnostics are provided in Supplementary Data 2.

## Abbreviations

AEM: adjusted entry mean
AGR: absolute growth rate
CHA: convex hull area
DLI: daily light integral
CV: coefficient of variation
DAT: days after transplanting into rhizotrons
HvDRR: barley double round-robin population
LOD: logarithm of odds
LRL: lateral root length
PH: plant height
PLA: predicted leaf area
PRL: planar root length
PRL/PLA: planar root length per predicted leaf area
PRL/ScLA: planar root length per scanned leaf area
PVE: percentage of phenotypic variance explained
QTL: quantitative trait locus
RGR: relative growth rate
RGR_CHA_: relative growth rate of convex hull area
RGR_LRL_: relative growth rate of lateral root length
RGR_PH_: relative growth rate of plant height
RGR_PLA_: relative growth rate of predicted leaf area
RGR_PRL_: relative growth rate of planar root length
RGR_RSD_: relative growth rate of root system depth
RGR_RSW_: relative growth rate of root system width
RGR_SRL_: relative growth rate of seminal root length
RIL: recombinant inbred line
RSD: root system depth
RSW: root system width
ScLA: scanned leaf area measured destructively
SD: standard deviation
SDW: shoot dry weight
SFW: shoot fresh weight
SL: shoot length
SNP: single nucleotide polymorphism
SRL: seminal root length
SV: structural variant
TN: tiller number
AUC: area under the growth trajectory
REML: restricted maximum likelihood
RMSE: root mean squared error
ANOVA: analysis of variance

## Figure and table index

Figure 1 — Harvest trait variation

Figure 2 — Six-trait temporal trajectories

Figure 3 — Plant-level Spearman correlations

Figure 4 — Full physical QTL intervals and literature comparison regions

Table 1 — Descriptive statistics and heritability of harvest traits

Table 2 — QTLs for endpoint and RGR traits

## Supplementary Materials

Figure S1 — Environmental conditions during the three phenotyping runs

Figure S2 — Harvest distributions by subpopulation

Figure S3 — Daily RIL significance and H^2^

Figure S4 — Observed interval AGR

Figure S5 — Individual-plant full-trajectory curve examples

Figure S6 — Original-window observed versus curve-derived RGR

Figure S7 — Temporal QTL detections using original per-scan thresholds

Figure S8 — Experimental layouts for runs 1–3

Figure S9 — Standardized AEM/H^2^ model diagnostics

Figure S10 — Sampling support and split dates

Figure S11 — Plant-level original RGR distributions

Figure S12 — Within-experiment RGR repeat agreement

Figure S13 — Segmented procedure illustrations

Table S1 — Environmental settings for the three phenotyping runs

Table S2 — Significance tests and subpopulation means of harvest traits

Table S3 — Daily RIL differences and heritability

Table S4 — Observed absolute growth rates and growth-curve summaries

Table S5 — Observed and curve-derived RGR on identical time windows

Table S6 — Spearman correlations among endpoint, ratio and relative growth rate traits

Table S7 — Temporal QTL detections

Table S8 — Candidate genes in endpoint and RGR QTL support intervals

Table S9 — Shared candidate genes across QTL support intervals

Table S10 — Literature QTL catalog and positional overlaps with HvDRR QTLs

Table S11 — Within-study QTL overlap and comparisons with previous studies in matched HvDRR subpopulations

Table S12 — Reference-adjusted AEM and genotype-random model diagnostics

Supplementary Data 1 — Temporal observations, observed AGR, curve parameters and RGR source values.

Supplementary Data 2 — Split-date and original RGR diagnostic source tables.

