## Supplementary material for "Temporal phenotyping reveals root and shoot growth dynamics QTLs in a barley recombinant population": All Supplementary Figures

Figures S1–S13 are included in this document. Tables S1–S12 and Data files S1–S2 are supplied as separate Excel files.

#### Contents

##### Supplementary Figures


Figure S1. Environmental conditions during the three phenotyping runs.
Figure S2. Harvest distributions by subpopulation.
Figure S3. Daily RIL significance and $H^2$.
Figure S4. Observed interval AGR.
Figure S5. Individual-plant full-trajectory curve examples.
Figure S6. Original-window observed versus curve-derived RGR.
Figure S7. Temporal QTL detections using original per-scan thresholds.
Figure S8. Experimental layouts for runs 1–3.
Figure S9. Standardized AEM/$H^2$ model diagnostics.
Figure S10. Sampling support and split dates.
Figure S11. Plant-level original RGR distributions.
Figure S12. Within-experiment RGR repeat agreement.
Figure S13. Segmented procedure illustrations.


##### Supplementary Tables


Table S1. Environmental settings for the three phenotyping runs.
Table S2. Significance tests and subpopulation means of harvest traits.
Table S3. Daily RIL differences and heritability.
Table S4. Observed absolute growth rates and growth-curve summaries.
Table S5. Observed and curve-derived RGR on identical time windows.
Table S6. Spearman correlations among endpoint, ratio and relative growth rate traits.
Table S7. Temporal QTL detections.
Table S8. Candidate genes in endpoint and RGR QTL support intervals.
Table S9. Shared candidate genes across QTL support intervals.
Table S10. Literature QTL catalog and positional overlaps with HvDRR QTLs.
Table S11. Within-study QTL overlap and comparisons with previous studies in matched HvDRR subpopulations.
Table S12. Reference-adjusted AEM and genotype-random model diagnostics.


Tables S1–S12 are supplied as separate Excel workbooks: TableS1.xlsx to TableS12.xlsx.

##### Other Supplementary Files

Data file S1. Individual-plant observations, observed interval absolute growth rates, growth-curve parameters, and derived dynamic traits (SupplementaryData1.xlsx).
Data file S2. Summary statistics for selected split dates and relative growth rates, with sample counts, split-date selection diagnostics, and agreement between biological replicates (SupplementaryData2.xlsx).

### Supplementary Figures

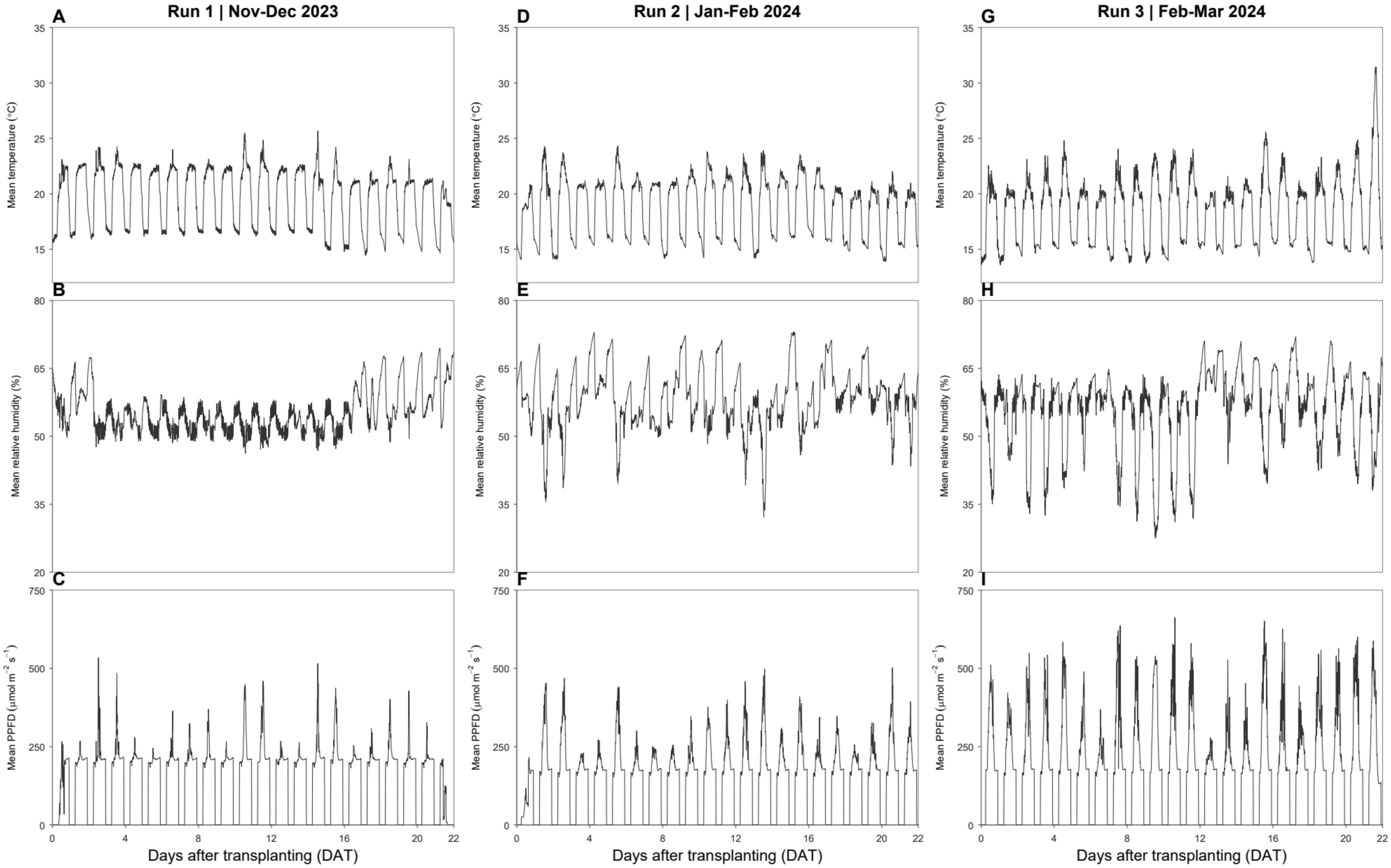


**Fig. S1. Environmental conditions during the three phenotyping runs.**

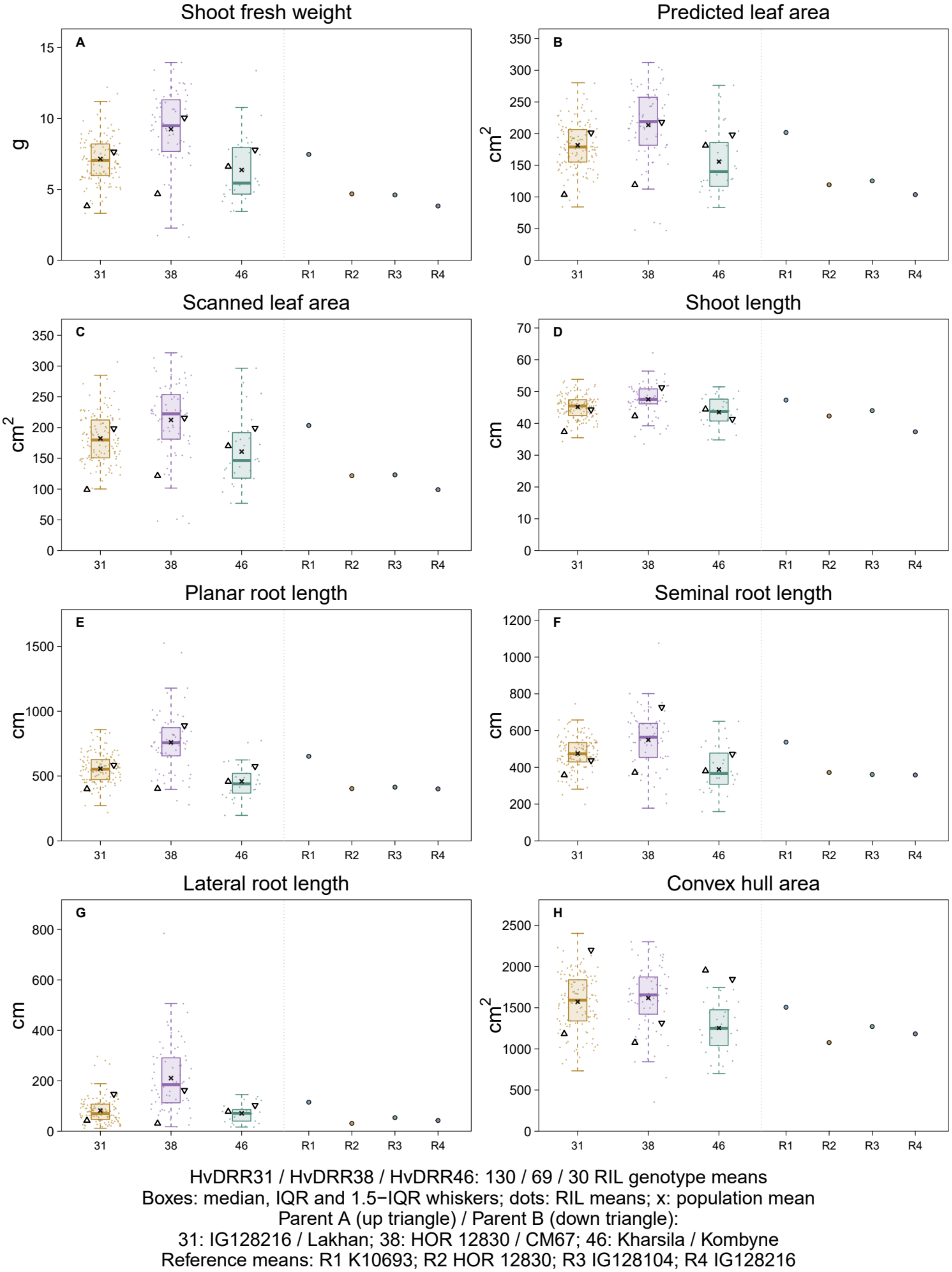


**Fig. S2. Harvest distributions by subpopulation.**

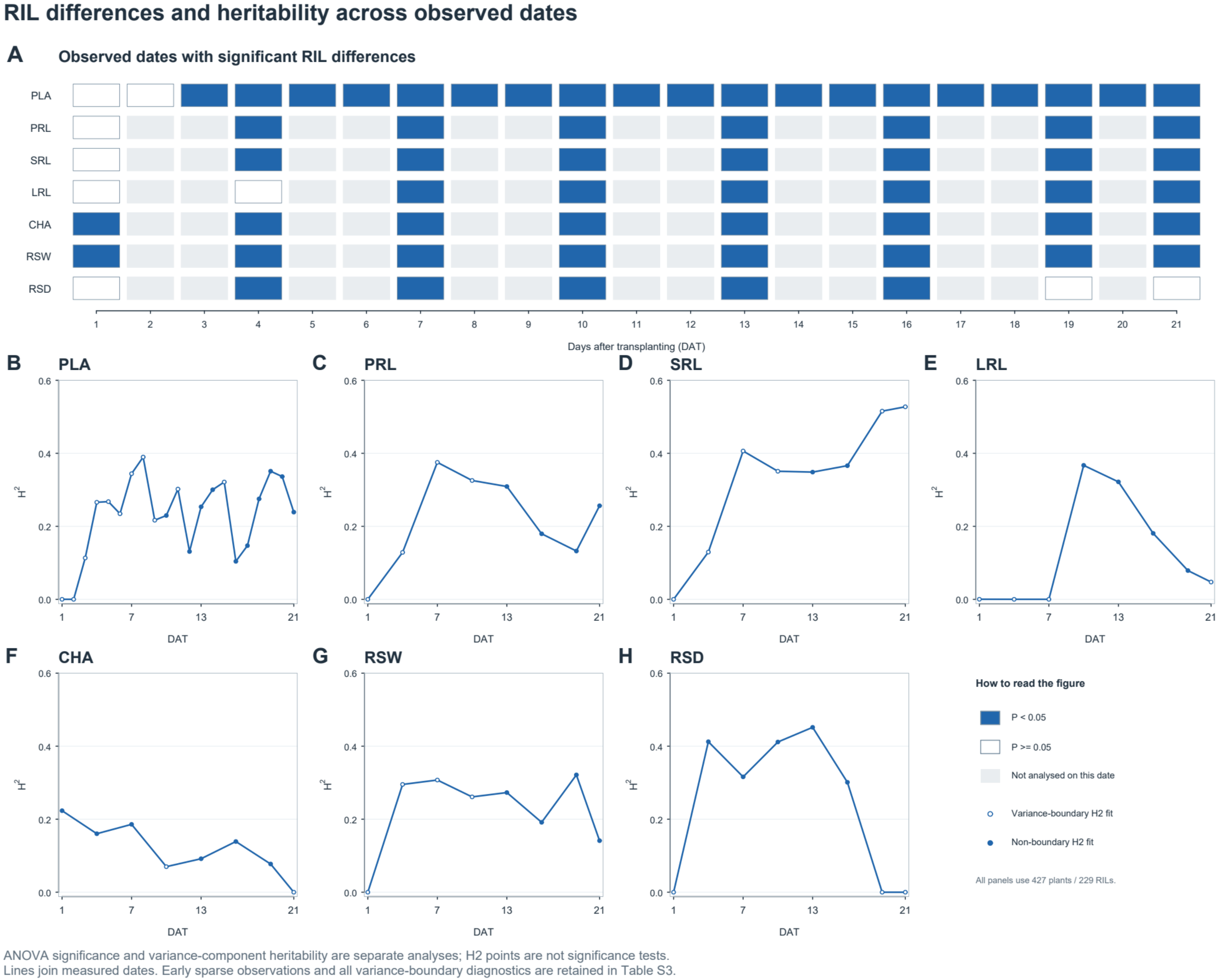


**Fig. S3. Daily RIL significance and $H^2$.**

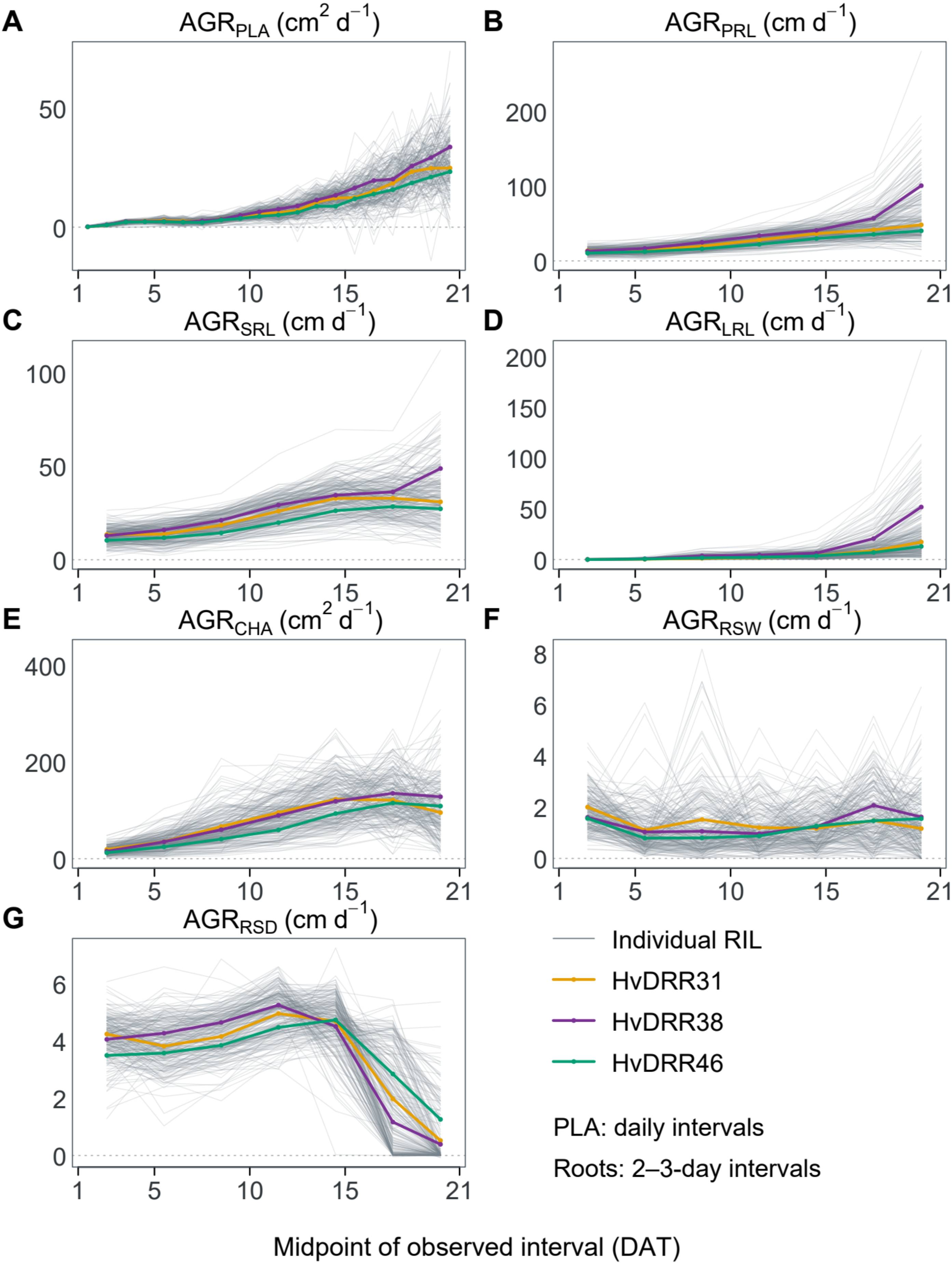


**Fig. S4. Observed interval AGR.**

### Figure S5 | Representative full−trajectory growth−curve fits

Deterministic median−error examples; curves cover 1−21 DAT and observations include recorded zero values

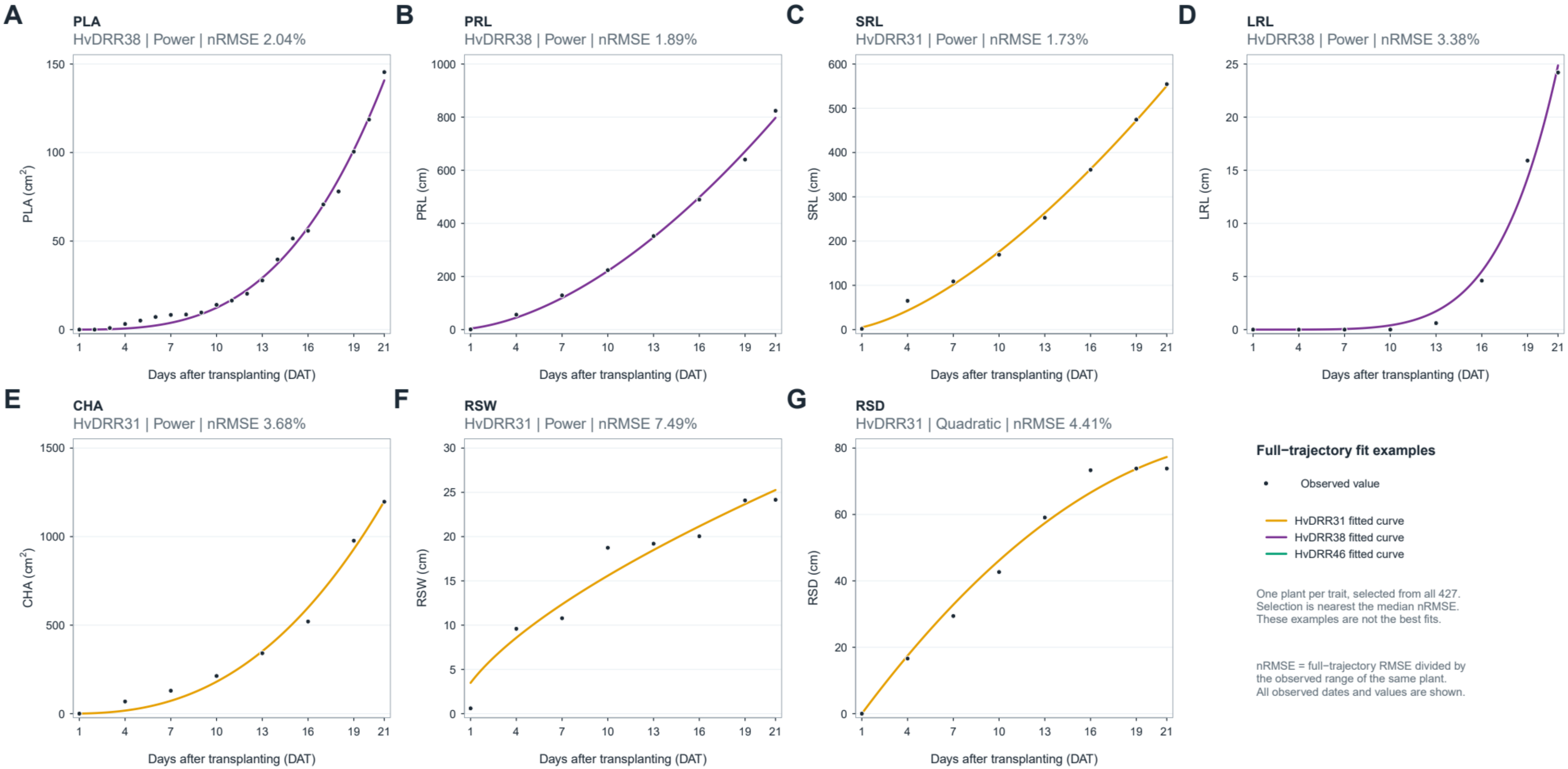


Power curves are shown for PLA, PRL, SRL, LRL, CHA and RSW; RSD uses the selected nonnegative monotone quadratic model.
Family selection was based on leave−one−date−out prediction.
These raw, descriptive examples do not establish a common transition date or an optimal RGR time window. No confidence intervals are shown.

**Fig. S5. Individual-plant full-trajectory curve examples.**

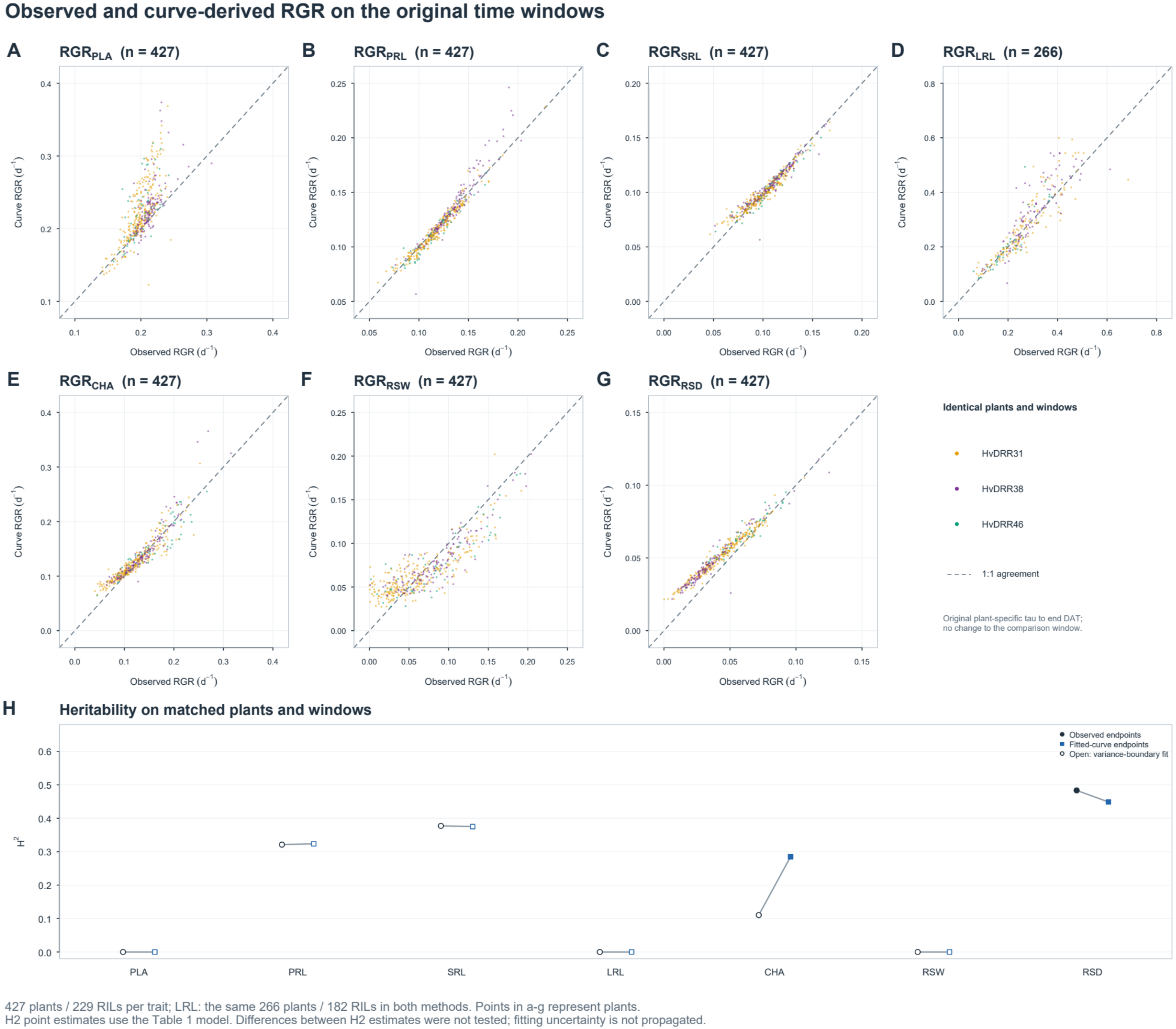


**Fig. S6. Original-window observed versus curve-derived RGR.**

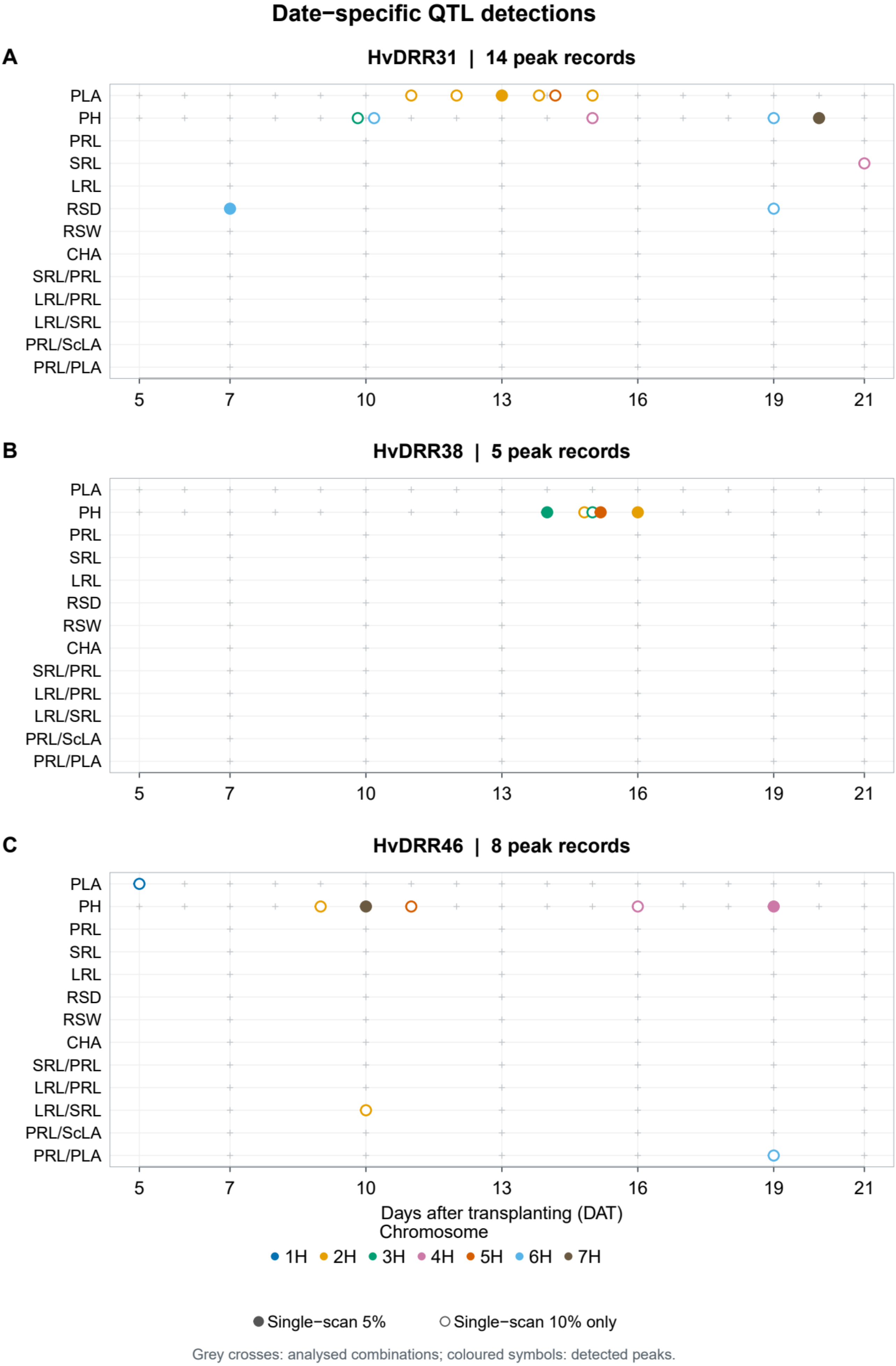


**Fig. S7. Temporal QTL detections using original per-scan thresholds. Page 1 of 2.**

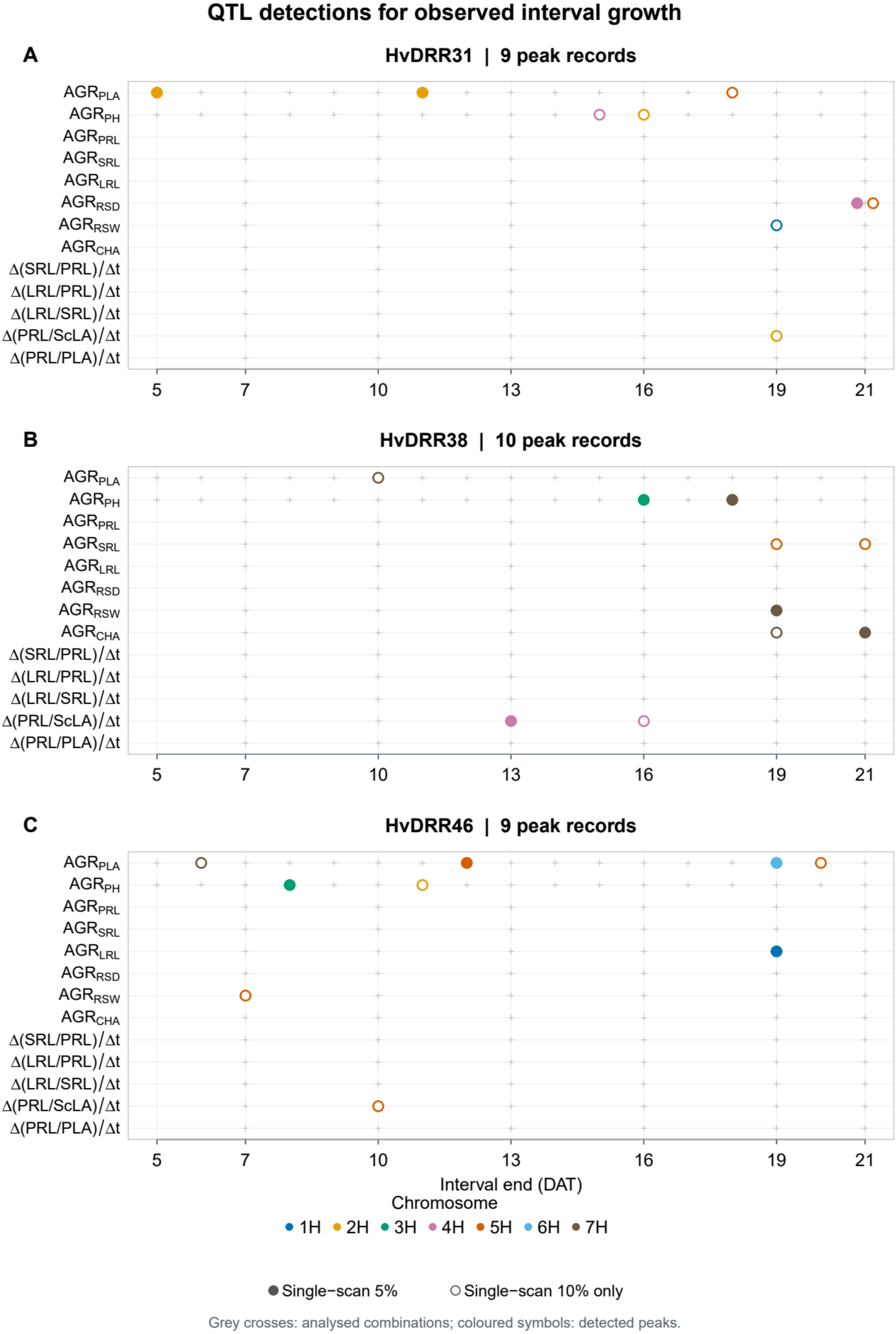


**Fig. S7. Temporal QTL detections using original per-scan thresholds. Page 2 of 2.**

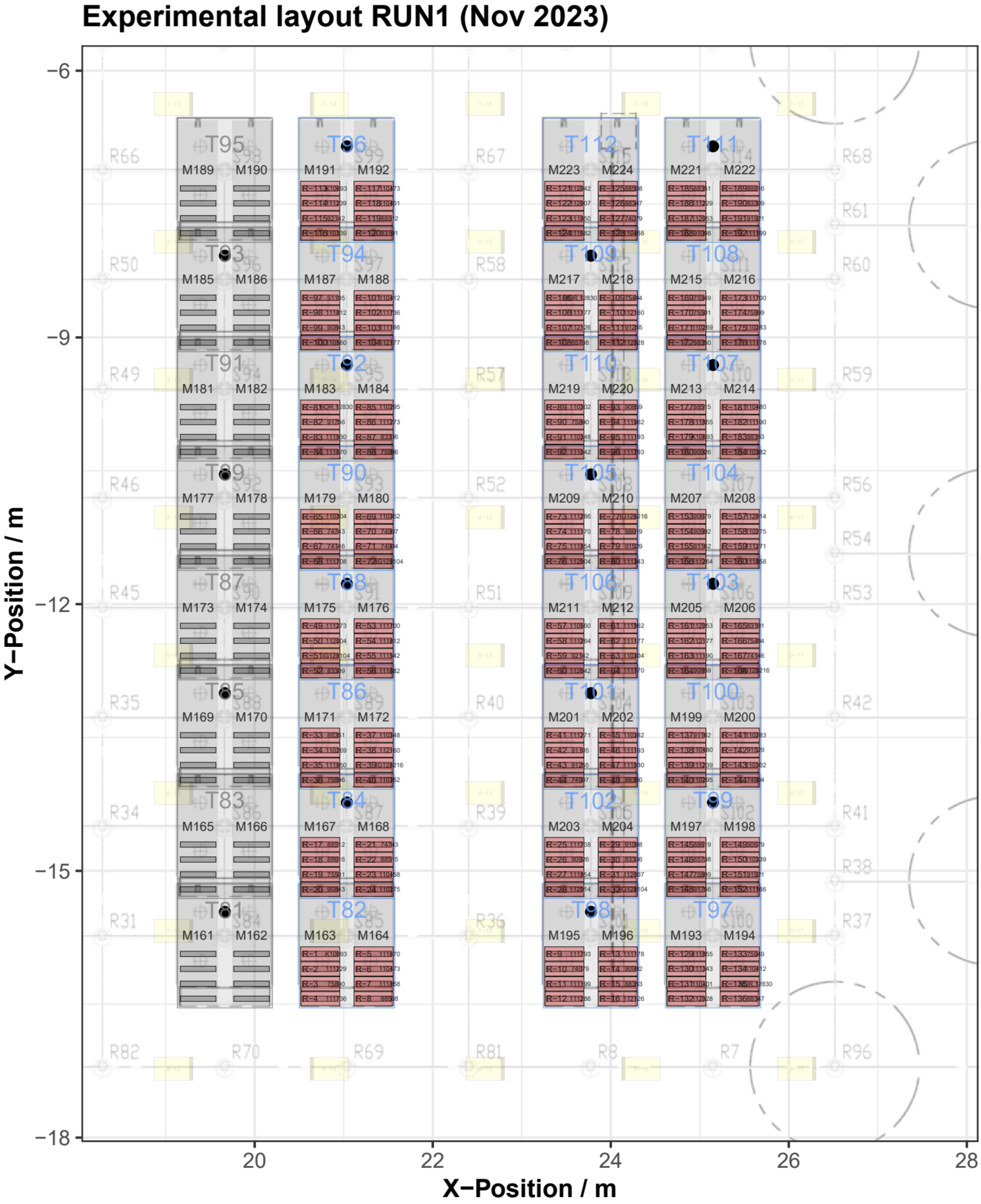



**Fig. S8. Experimental layouts for runs 1–3. Page 1 of 3.**

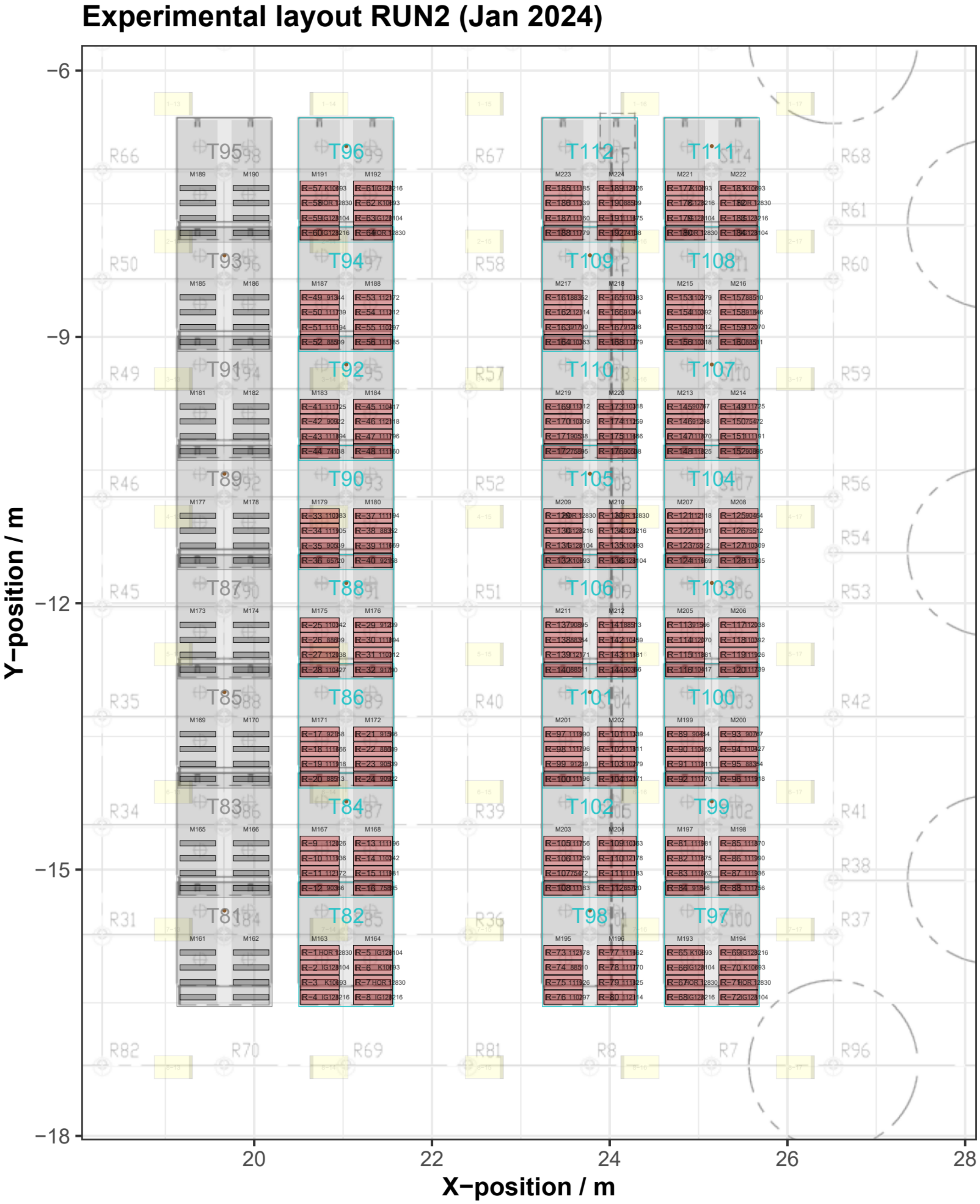


**Fig. S8. Experimental layouts for runs 1–3. Page 2 of 3.**

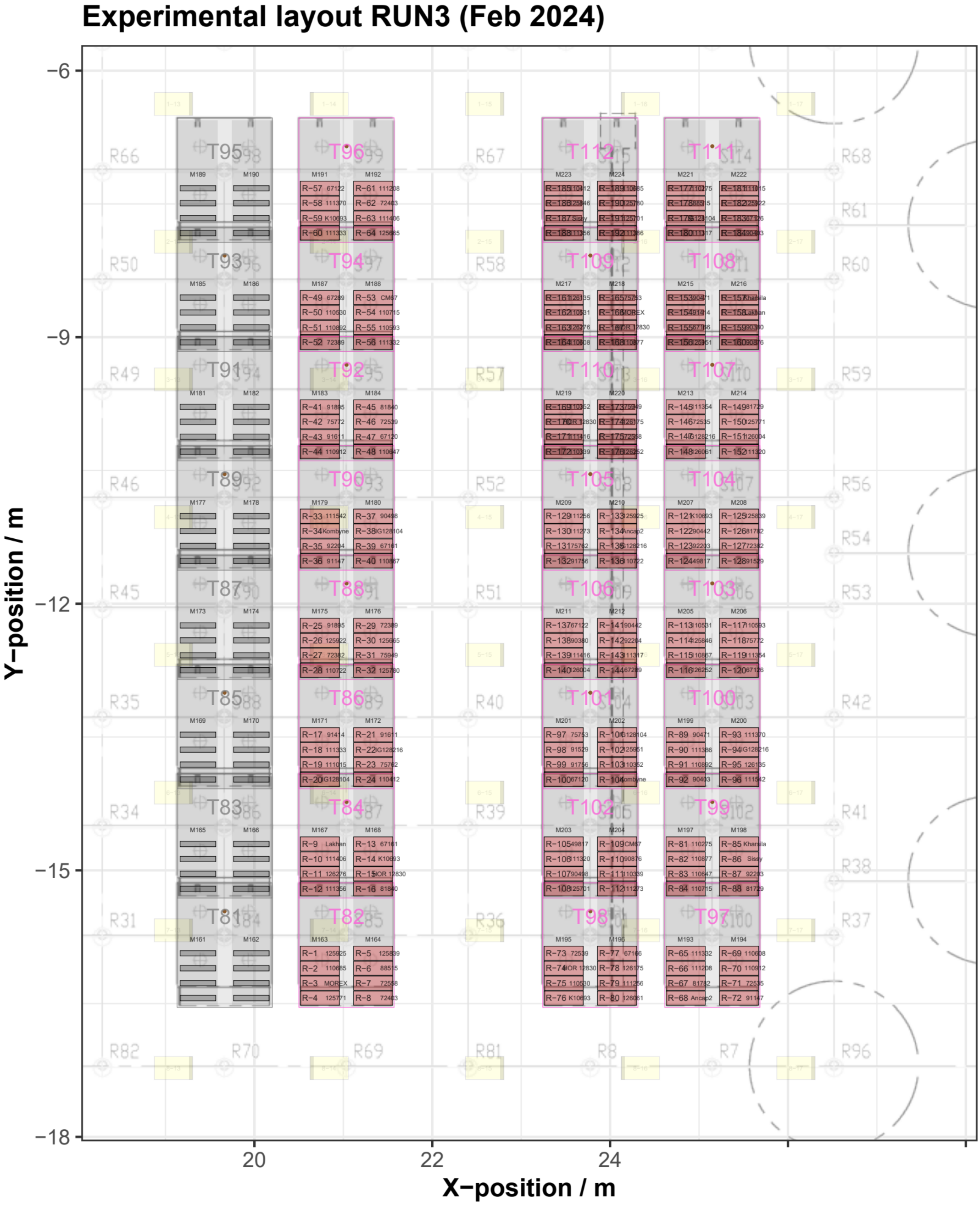


**Fig. S8. Experimental layouts for runs 1–3. Page 3 of 3.**

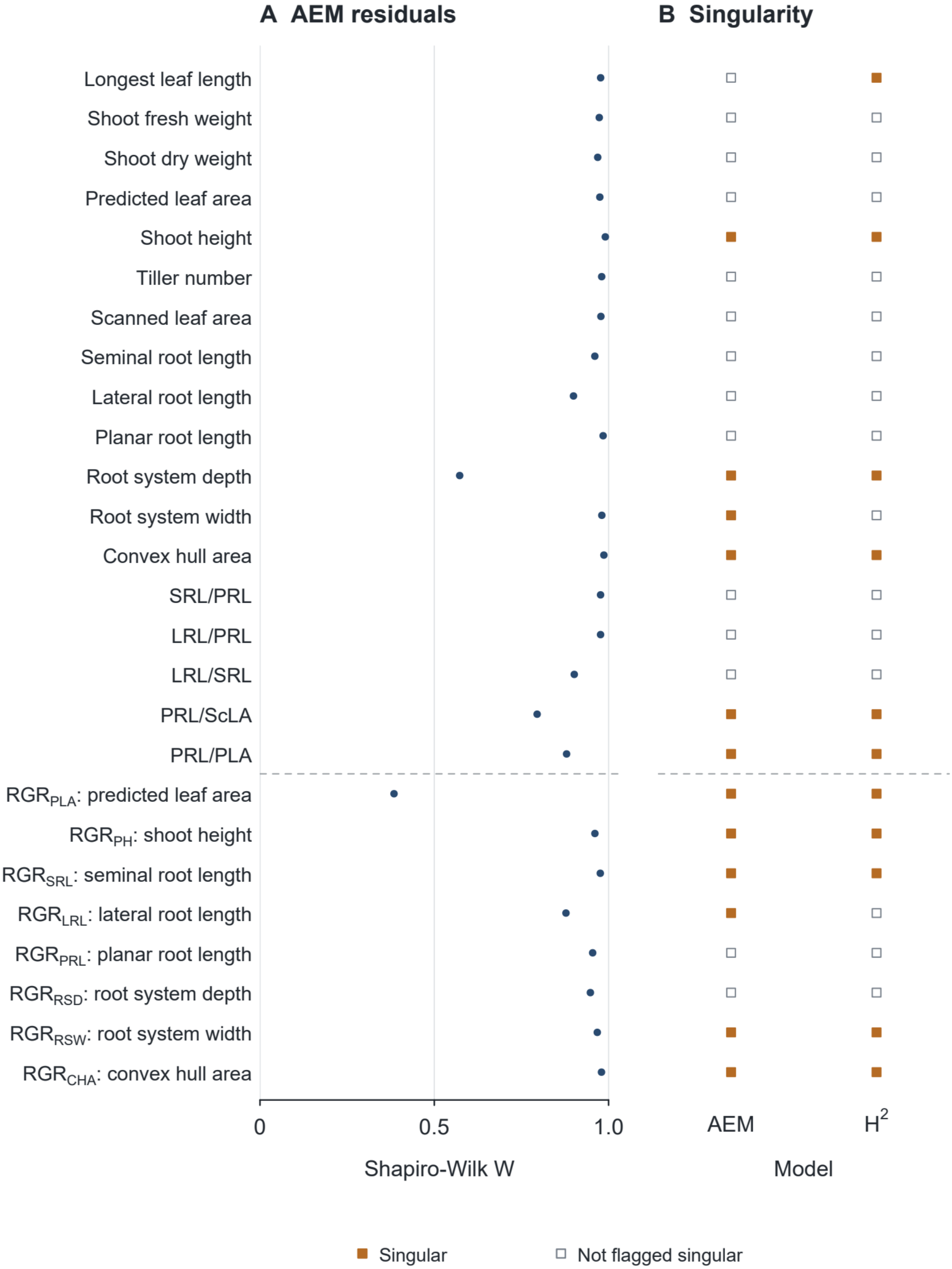


**Fig. S9. Standardized AEM/$H^2$ model diagnostics.**

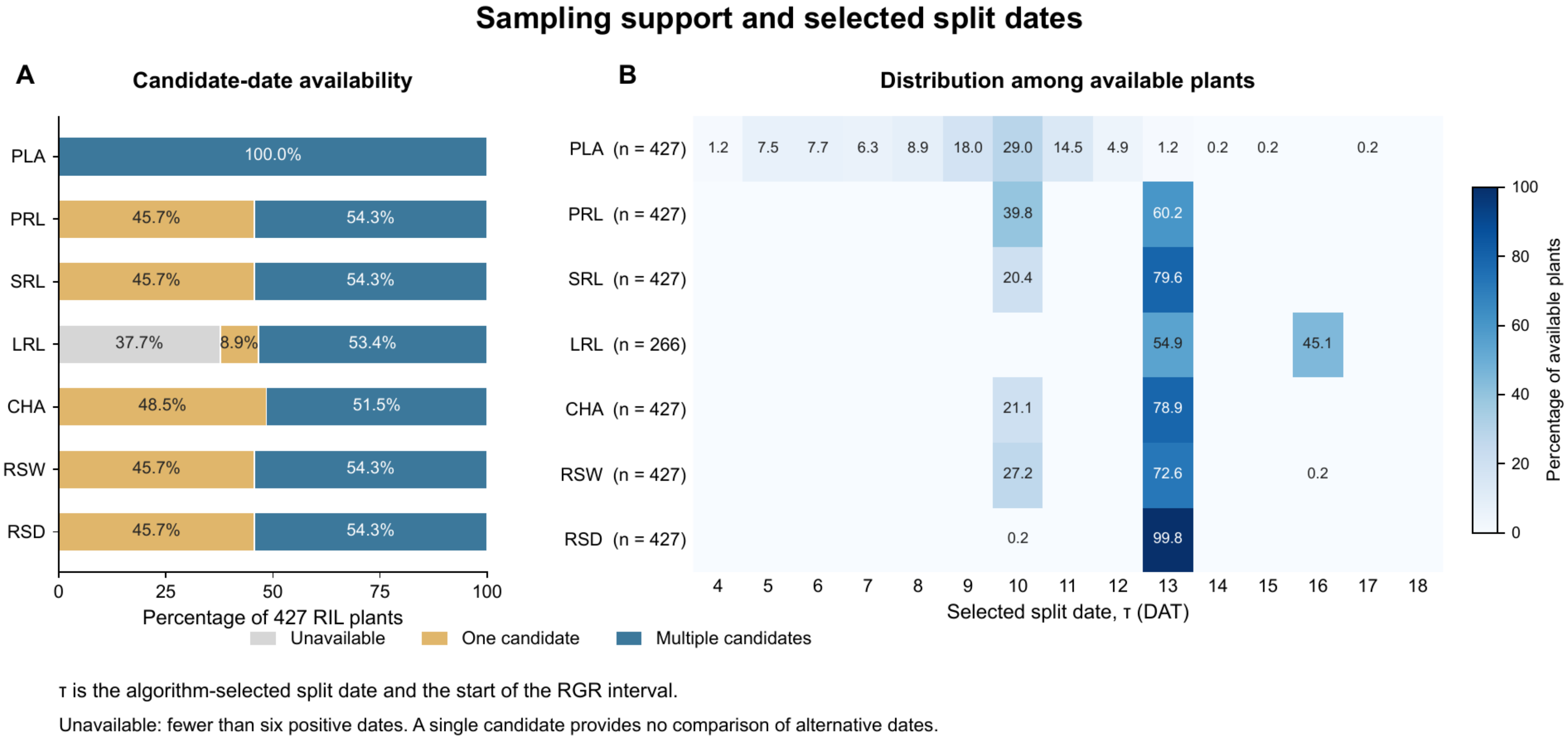


**Fig. S10. Sampling support and split dates.**

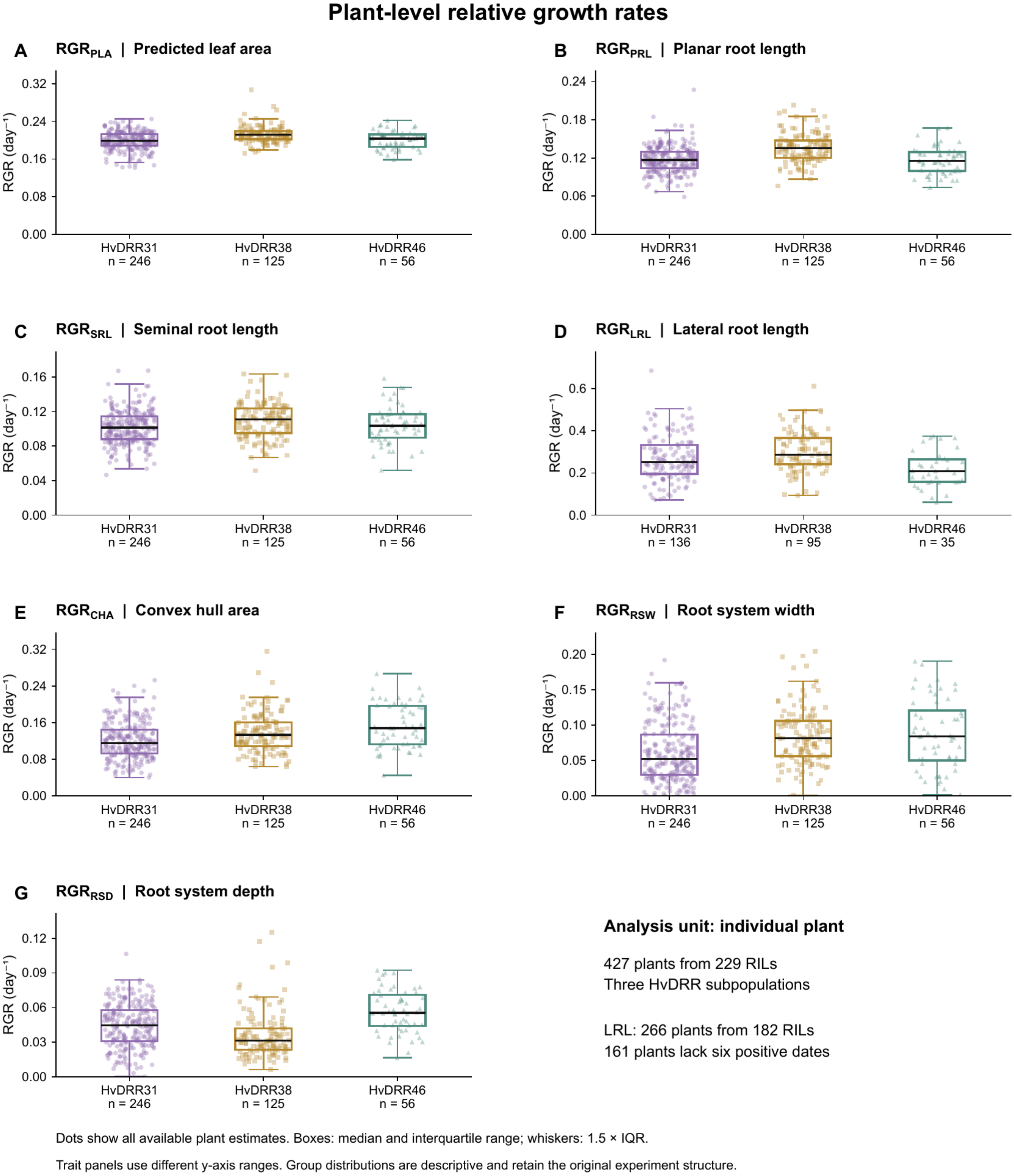


**Fig. S11. Plant-level original RGR distributions.**

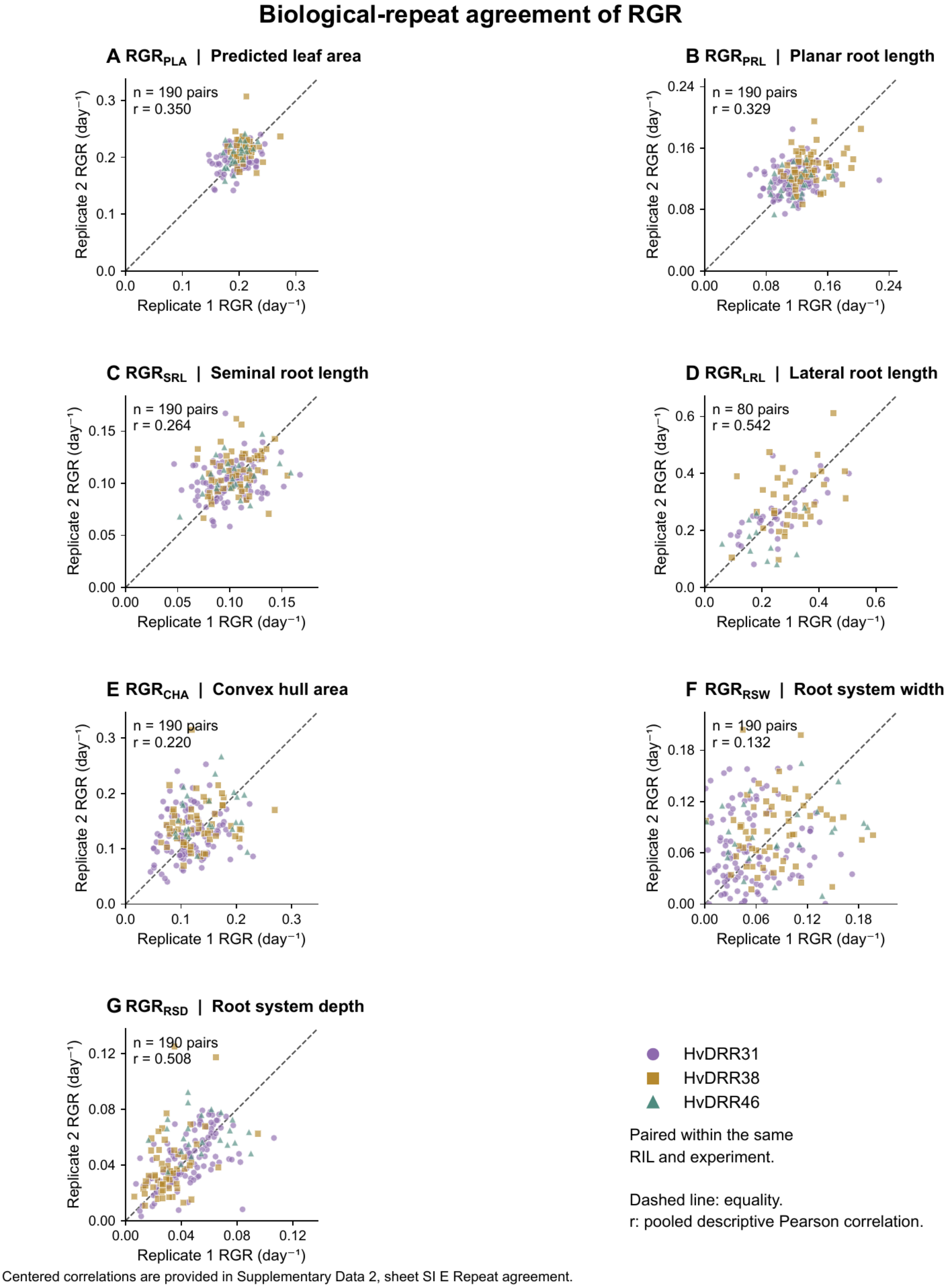


**Fig. S12. Within-experiment RGR repeat agreement.**

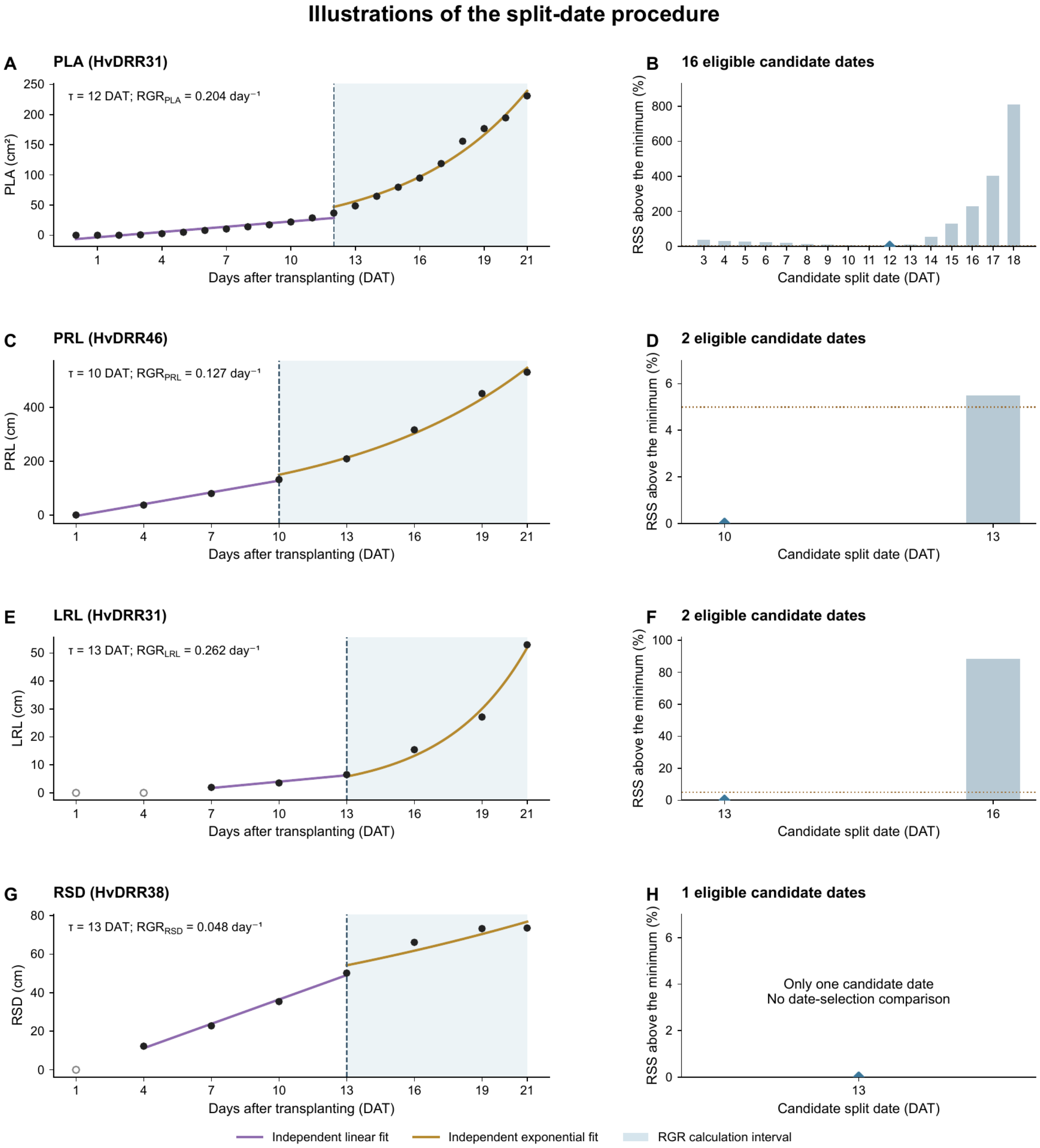


**Fig. S13. Segmented procedure illustrations.**
